# Technical and pharmacological evaluation of an RFID-enabled force-sensing home-cage system for mice

**DOI:** 10.64898/2026.12.16.774510

**Authors:** Christian Spang Pedersen, Kim Fejgin, Tina Brønnum Pedersen, Valeriia Bondarenko, David Rådberg, Erik Gerdtsson, Liza Tchapanova Albrektson, François Gastambide

## Abstract

**Background:** Locomotor activity is widely used to characterize disease models and CNS drug effects. Conventional assays test mice singly in a novel environment; home-cage monitoring allows continuous recording in the housing environment, including pair-housed animals.

**New method:** We evaluated TrackPaw, a home cage combining force sensing and RFID to report distance travelled, time off the floor and time in the front zone. For technical evaluation, distance and front-zone time were compared with synchronized video (11 female C57BL/6 mice; one to three/cage). d-Amphetamine (2.0 mg base/kg, s.c.) was tested in cross-overs in male C57BL/6JCrl mice, pair-housed (light phase) and single-housed (both phases); haloperidol (0.16 mg/kg) was explored as an activity-reducing challenge.

**Results:** Across 554 animal-minutes, TrackPaw recorded 98.4 % of aggregate video distance. For 129 five-minute intervals, bias was −10.5 cm and 95 % limits of agreement were −143 to +122 cm (mean reference 641 cm). Front-zone time differed from video by a mean absolute 5.6 percentage points per minute. Holm-adjusted tests detected increased distance through 180 min in single-housed light-phase mice and 120 min in pair-housed and dark-phase mice. The light-phase haloperidol test was inconclusive because vehicle activity was too low after the first hour.

**Comparison with existing methods:** Historical beam-break records showed the expected amphetamine response without head-to-head testing. Home-cage recording avoided transfer, captured pre-dose activity and permitted pair-housed testing.

**Conclusions:** Under the evaluated conditions, TrackPaw measured aggregate distance close to video and detected amphetamine-induced hyperlocomotion. Interval-level agreement was weaker, and detection of reduced activity remains to be established at higher baseline activity.

## 1. Introduction

Locomotor activity is a widely used quantitative behavioural readout in preclinical neuroscience and drug discovery. It provides a sensitive measure of central nervous system effects and is used to characterize genetic and disease-relevant mouse models as well as explore the stimulant or activity-reducing properties of drug compounds (Simón et al., 2000; van den Buuse, 2010). Because locomotion can be recorded objectively over time, it is also well suited to evaluating the onset, magnitude and persistence of a pharmacological response.

Compounds that alter dopaminergic signalling illustrate the range of effects that can be studied with this readout. Acute d-amphetamine increases locomotor activity by enhancing dopaminergic signalling (Sulzer et al., 2005), and the resulting hyperlocomotion is used as a pharmacological model in studies of psychosis-like behaviour, antipsychotic activity and other dopamine-related mechanisms (van den Buuse, 2010). Conversely, antipsychotic compounds such as haloperidol can reduce locomotor activity (Simón et al., 2000; McOmish et al., 2012) when sufficient spontaneous activity is present to reveal a decrease. Amphetamine and haloperidol therefore provide complementary examples of increased and reduced activity, although the ability to detect either effect depends on the animals’ baseline activity and the conditions under which it is measured.

Locomotor activity is commonly measured in an open-field arena or a photobeam activity chamber (Alvarez et al., 2006; Yates et al., 2007; Schmidt et al., 2010; Eisener-Dorman et al., 2011; Becker et al., 2022; Gaines et al., 2022). In these conventional methods, mice are generally tested one at a time after transfer from their home cage to an unfamiliar test environment. Novelty-induced exploration can be useful when the scientific question concerns responses to a new environment or when a high baseline is needed to detect an activity-reducing effect. However, exploration declines as the animal habituates, so a compound may be administered while baseline activity is still changing. Transfer, handling and injection may also contribute to the recorded response.

At H. Lundbeck A/S, the routine locomotor activity assay uses a beam-break system (Ellegaard Systems A/S, Faaborg, Denmark), one mouse per test cage. The assay has been used for a range of pharmacological and genetic mouse models (Podhorna and Didriksen, 2004; Dencker et al., 2012; Pedersen et al., 2014; Nielsen et al., 2017; Qvist et al., 2017; Olsen et al., 2021). Testing one mouse per cage simplifies measurement and attribution, but it temporarily removes group-housed mice from their usual social context and requires one test cage for each animal. Where individual animals can be identified reliably, recording pair- or group-housed mice may better preserve their normal housing conditions, avoid temporary isolation during testing and increase experimental capacity. Recording group-housed mice in their home cage may add further value by avoiding transfer to a separate apparatus, providing activity before dosing in the same environment, and allowing observation over longer periods. These potential advantages do not make home-cage and test-cage assays interchangeable: they measure behaviour in different environmental contexts and may be preferable for different scientific questions.

Automated home-cage monitoring enables behaviour to be recorded over hours or days with little experimenter intervention. It has been proposed as a means of supporting refinement and reproducibility and of capturing behavioural information beyond a single locomotor count (Jhuang et al., 2010; Richter, 2020; Voikar and Gaburro, 2020; Gaburro and Mandillo, 2026). Home-cage systems have been used to measure locomotor activity in group-housed mice (Sun et al., 2024) and to examine the effects of dopaminergic drugs (Park et al., 2023), and several systems have been compared after pharmacological challenges (Robinson and Riedel, 2014). Force-plate actometry derives locomotion and other movement-related measures from the forces exerted on the cage floor (Fowler et al., 2001). When combined with radio-frequency identification (RFID), a force-sensing floor can attribute measurements to individually identified mice in a standard cage containing bedding and enrichment, where overhead video may be obstructed. Nevertheless, detecting a drug response in the expected direction shows that a system is responsive, but does not by itself establish how closely its measurements agree with an external reference.

Here, we evaluated TrackPaw (TrackPaw Scientific AB, Lund, Sweden), a type III home cage equipped with a force-sensing floor and RFID. The system continuously reports distance travelled, time off the floor and time in the front zone for individually identified mice. We had four objectives: (1) to quantify the agreement of distance travelled and time in the front zone with synchronized overhead video; (2) to test detection of a known stimulant response using d-amphetamine at 2.0 mg base/kg subcutaneously, the dose and route used in Lundbeck’s routine beam-break assay; (3) to examine whether the response was detected in pair-housed and single-housed mice and during the light and dark phases; and (4) to explore, without a validation claim, whether reduced activity could be detected using haloperidol. Daily body-weight estimation was evaluated against scale weights as a secondary system output. Historical beam-break records were used to confirm the expected response to the amphetamine challenge in the conventional assay, but not to assess agreement or relative sensitivity between the two systems.

## 2. Materials and methods

The study had two parts: a technical evaluation of agreement with overhead video, and three pharmacological runs in one cohort of mice at H. Lundbeck A/S, which tested whether drug-induced changes in home-cage activity were detected (Table 1). Table S1 gives the conditions of each part in detail. Historical records from Lundbeck’s routine beam-break assay, used only to show the expected response to the same amphetamine dose, are described in the Supplementary methods.

**Table 1.** Study components and their main conditions. Table S1 gives further detail.

| **Component** | **Site and set-up** | **Animals** | **Phase and treatment** | **Recording** |
|---|---|---|---|---|
| Agreement with video (technical evaluation) | Truly Labs, Lund; a TrackPaw cage filmed from above, without nesting material, food hopper or water bottle | 11 female C57BL/6 mice, one to three per cage, in ten recording sessions | light phase; no drug | overhead video tracked with idtracker.ai and the floor recording; 554 shared animal-minutes |
| Pair-housed run | H. Lundbeck A/S; TrackPaw home cages with bedding, a house, nesting material and a shelf, two mice per cage | 32 male C57BL/6JCrl mice in 16 cages; data from 26 mice in 13 cages | light phase; cross-overs with 2.0 mg base/kg d-amphetamine and, six days later, 0.16 mg/kg haloperidol, each against vehicle | continuous floor recording across both cross-overs |
| Single-housed runs | H. Lundbeck A/S; TrackPaw home cages with bedding, a house, nesting material and a shelf, one mouse per cage | 16 male C57BL/6JCrl mice from the same cohort, the same 16 in both runs | light-phase run, then a dark-phase run nine weeks later under a reversed light/dark cycle; a cross-over with 2.0 mg base/kg d-amphetamine against saline in each | continuous floor recording from before the first dose to several days after the second |

### 2.1. Intended use and system description

TrackPaw is intended for continuous monitoring of the locomotor activity, cage use and body weight of individually identified laboratory mice, up to three per home cage, with regular bedding, nesting material and enrichment.

The system is a standard high type III mouse cage, 16 cm high, on a factory-calibrated force-sensing floor (Figure 1). The 365 mm by 204 mm animal-facing floor is divided into a grid of 5 by 3 sensing cells, each a plate on three piezoresistive force sensors with its own RFID reader coil. Each mouse carries a subcutaneous RFID transponder, by which the system identifies it. The system reports three measures per mouse per minute, and body weight once a day.

**Figure 1.**
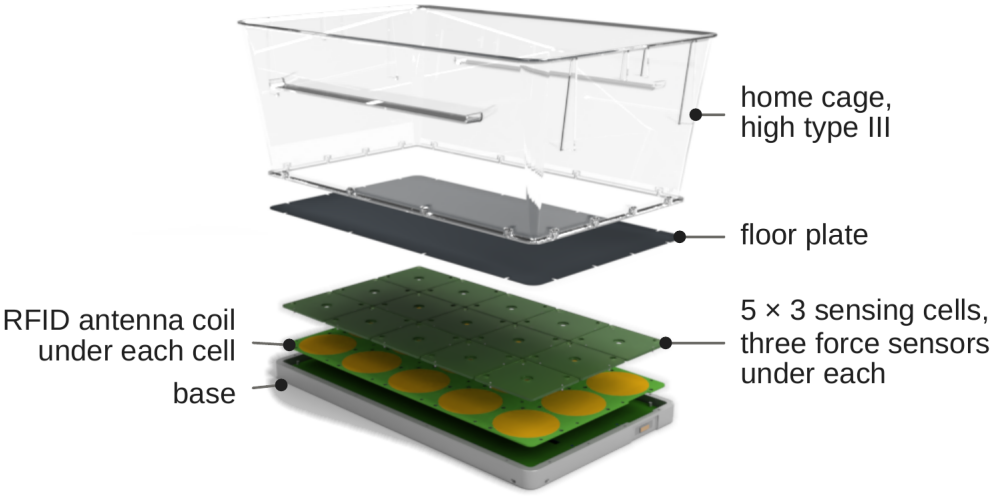
The TrackPaw cage floor in exploded view, each layer named: the type III home cage, the floor plate, the grid of 5 by 3 sensing cells beneath it, with three force sensors and an RFID antenna coil under each cell, and the base. The front-zone measure uses the front two and the back two of the five columns of cells and leaves out the middle column.

**Distance travelled**, the primary outcome, is movement across the floor in centimetres. **Time off the floor** is the share of recorded time a mouse spends above the floor, for example on the wire-bar lid, the food hopper or a shelf; movement during these periods does not count as distance. **Time in the front zone** is the time a mouse spends in the front two of the floor’s five columns of cells, as a percentage of its time in the front two and back two columns, excluding the middle column. The front holds the food hopper and water bottle, so the measure separates the feeding end of the cage from the back. **Body weight** is estimated once a day for each mouse as the median of its weight observations over the day, and was compared with scale weights in the single-housed runs (Supplementary methods).

All recordings in this study were processed with one fixed build of version 6 of the system’s signal-processing software, referred to as corealgo v6. The signal-processing algorithms are proprietary. The rules that define each measure are given in Section 2.2 and the Supplementary methods.

### 2.2. Data acquisition and processing

Force signals from all cells are sampled synchronously at 122 Hz, and the RFID coil under each cell reads the transponder of a mouse standing on it. During recording, each cell’s tare load is re-estimated continuously while no mouse is on it, so that bedding and enrichment moved across the floor are not counted as load. The software tracks movement from the force signals and assigns identities to the tracks from the RFID reads.

Distance accrues only when the tracked position moves more than 25 mm from each of the two most recently counted positions, which excludes postural sway and sensor noise. A mouse is classified as off the floor when its tag is not read and the floor load is lower than in recent periods with every mouse on the floor, independently of movement tracking. The front-zone measure places the mouse in a column from its most recent RFID read.

Each mouse’s per-minute values were aligned to its own dosing time and aggregated into 5-minute bins from −45 to +200 min. The bin labelled 0 min includes handling and injection, and covers the first five minutes after dosing. Within a bin, distance is summed, and time off the floor and time in the front zone are expressed as percentages of recorded time and recorded front and back time, respectively. Following Lundbeck’s routine analysis of the assay, these bins were then combined into a 45-minute pre-dose window (−45 to 0 min) and six consecutive 30-minute post-dose windows from 0 to 180 min, for which distance was summed and the two percentage measures were averaged.

### 2.3. Agreement with video

Agreement with video was measured at Truly Labs, a contract research laboratory in Lund, Sweden, using the same TrackPaw hardware (Figure 1) and software version as the pharmacology runs. Eleven female C57BL/6 mice (Janvier) were filmed in ten recording sessions during the light phase, with one, two or three mice per cage, while the floor recorded. Nesting material, the food hopper and the water bottle were removed so that the mice were not hidden from the camera, which was mounted 40 cm above the floor of the open cage. Recordings with four and five mice per cage were made in the same series but were not analysed, since the evaluated system is intended for up to three mice per cage (Section 2.1).

The video was tracked with idtracker.ai (version 3), giving one trajectory per mouse, calibrated to millimetres and aligned to the floor recording by clock time. Each video identity was matched to the mouse’s RFID transponder (Mini-microchip ID-162mini; AEG ID, Germany). The trajectories were filtered with the counting rule of the distance measure, so that both methods measured the same quantity, and the video position was classified into the same front and back columns as the RFID readout. Minutes were selected by video coverage, independently of movement, and minutes without counted movement were kept with zero reference distance. Of 555 eligible minutes, one had an undefined TrackPaw front-zone value and was excluded, leaving 554 animal-minutes for both measures. These were grouped into 129 five-minute bins of one to five eligible minutes each, without extrapolation to five minutes (Supplementary methods).

TrackPaw derived both measures with deterministic rules, without classifier training or fitted model weights. The same recordings had also informed software development, so this part of the study is a technical evaluation of agreement, not an independent validation.

For distance, the pooled ratio was total TrackPaw distance divided by total video distance, calculated for all recordings, for each number of mice per cage and for each recording session. Agreement within bins was described by the mean absolute difference, the mean difference (bias) and Bland–Altman 95 % limits of agreement for repeated measurements (Bland and Altman, 1999), with cluster-bootstrap confidence intervals for the bias. Front-zone agreement was described by the mean absolute difference in percentage points, per minute and per bin.

### 2.4. Animals, housing and ethics

The three home-cage runs were conducted at H. Lundbeck A/S in one cohort of 32 male C57BL/6JCrl mice (Charles River, Germany), which arrived on 16 April 2026 at about 5 weeks of age and 17 to 20 g. They were delivered naive from the breeder with SPF status, and the vendor’s FELASA health certificates had no positive findings for the infectious agents tested. On the day they arrived, each mouse was implanted subcutaneously with an RFID transponder (RFID Micro chip Tag (mini); Kar-Mil, Denmark) under brief isoflurane anaesthesia and housed with a cage-mate in an instrumented cage. The mice were drug-naive when the pair-housed run began six days later. Sixteen of them, one from each cage, then continued into the two single-housed runs, having received amphetamine and haloperidol once each.

The cages held aspen bedding (Tapvej, Brogaarden, Denmark), a house (Dome Home, Brogaarden, Denmark), nesting material (Paper Wool, Scanbur, Denmark) and a custom polycarbonate shelf. The mice had free access to food and tap water and were kept at 21 ± 1 °C and 30 to 70 % humidity under a 12 h light/dark cycle with lights on at 06:00; for at least two weeks before the dark-phase run, they were kept on a reversed cycle, lights off from 06:00 to 18:00, which placed the dark phase in working hours. The mice were picked up with a tunnel during care and for dosing. The mice were inspected at least once daily. All mice completed the studies in good condition: no adverse effects were observed, no interventions were needed, no mouse died or reached a humane endpoint, and every mouse was dosed on every dosing day of its run.

The experiments were carried out in accordance with the Danish legislation regulating animal experiments, Act No. 63 of 19/01/2024 and Order No. 1065 of 25/09/2024, and with the specific licence for this experiment issued by the Danish Animal Experiment Inspectorate. The video recordings at Truly Labs were made under ethics permit 5.8.18-13468/2022. Dosing was not blinded, and all outcomes were computed automatically, without human scoring. The sample size was set by the number of instrumented cages available. This study is reported in accordance with the ARRIVE guidelines 2.0 (Percie du Sert et al., 2020).

### 2.5. Pharmacological experiments

Each run was a two-period, two-sequence cross-over in which every mouse, or every cage in the pair-housed run, received the active compound on one dosing day and vehicle on the other (Figure 2). The order in which the two treatments were given, active compound first or vehicle first, is referred to as the sequence. Mice were dosed cage by cage, and each mouse’s dosing time was recorded and used to align its data.

**Figure 2.**
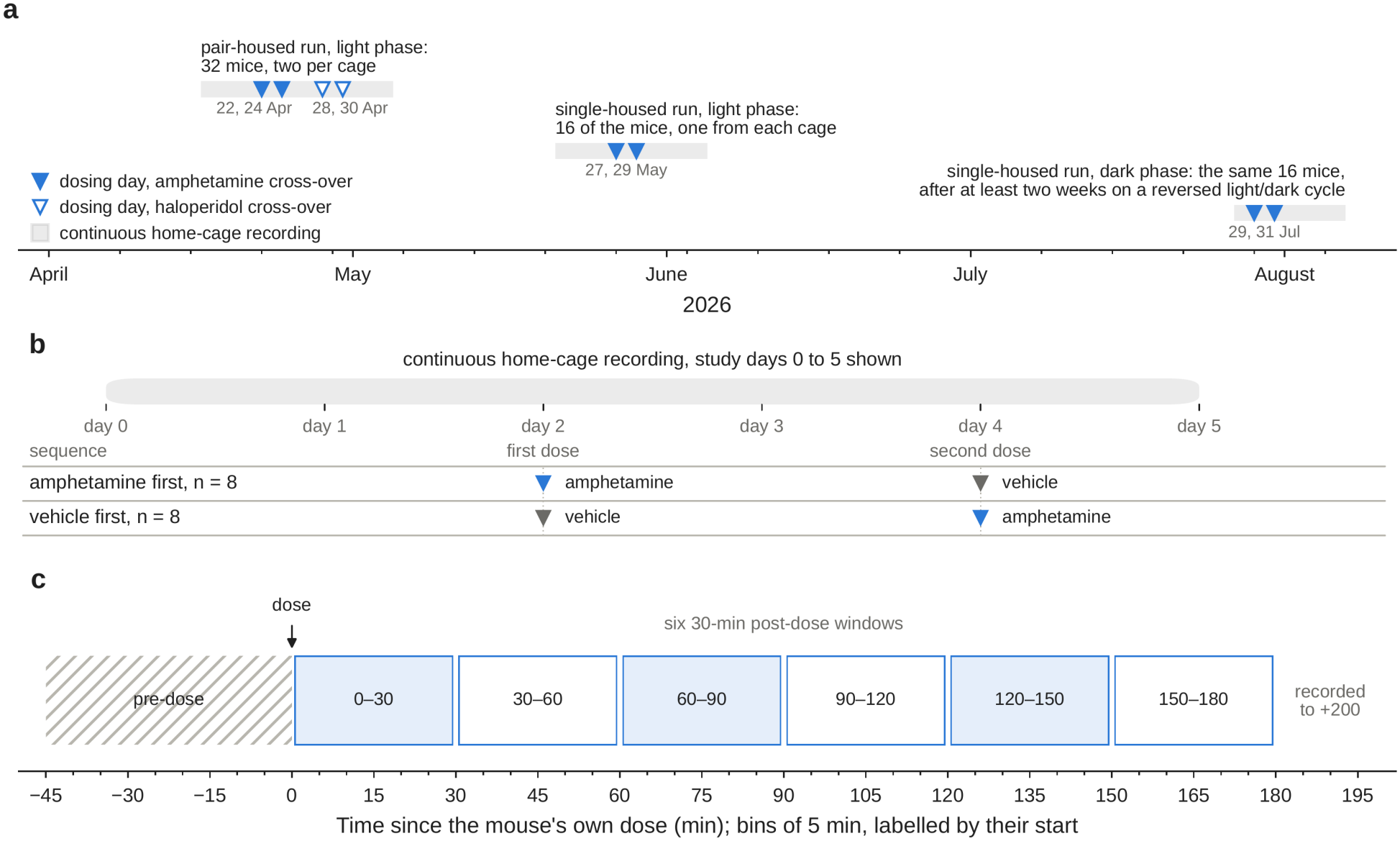
Study design. (a) The three runs: the recording of each run, its dosing days and its mice, the single-housed mice drawn one from each cage of the pair-housed run. (b) In each single-housed run, each mouse received both vehicle and amphetamine, one treatment per dosing day, and was recorded continuously in its home cage (shown for the light-phase run; the dark-phase run followed the same design on the same study days). (c) The analysis covers a 45-minute pre-dose window and six 30-minute post-dose windows, using 5-minute bins labelled by their start.

The pair-housed run came first, in the light phase: an amphetamine cross-over (Figure 2a) followed six days later by a haloperidol cross-over. Doses were given from 07:01 to 07:30, about one hour into the light phase. Sequences alternated with cage number, a systematic allocation rather than a randomization, and cage-mates shared a sequence, which they kept for both cross-overs. About five weeks later, the 16 mice were single housed and tested in an amphetamine cross-over in the light phase, on 27 and 29 May 2026 (Figure 2b). The sequences again alternated with cage number, 8 mice in each, and doses were given from 07:44 to 08:12, about two hours into the light phase. Nine weeks later, the same mice repeated the cross-over in the dark phase, in different instrumented cages and each keeping its sequence, on 29 and 31 July 2026. Doses were given from 10:30 to 10:40, about four and a half hours into the dark phase.

The single-housed light-phase run served as the reference experiment for amphetamine detection because, like the routine assay, it recorded one mouse per cage in the light phase at the same dose and route. This designation was made after the three runs had been recorded. It was not pre-specified and rests on the similarity in design. The pair-housed and dark-phase runs test whether detection holds under other conditions, and the haloperidol cross-over is exploratory.

d-Amphetamine (dexamphetamine sulfate, salt-to-base ratio 1.36; Fagron Nordics A/S, Copenhagen, Denmark) was given at 2.0 mg base/kg in isotonic saline, subcutaneously at 10 ml/kg, with isotonic saline as vehicle. This is the dose and route of Lundbeck’s routine beam-break assay, and the same formulation was used in all three amphetamine cross-overs. Haloperidol (Tocris Bioscience, Bristol, UK) was given at 0.16 mg/kg (Simón et al., 2000; McOmish et al., 2012), subcutaneously at 10 ml/kg, in 0.1 M tartaric acid with isotonic saline, adjusted to pH 4 or above with 0.1 M sodium hydroxide.

### 2.6. Statistical analysis

Each run was analysed separately as a two-period, two-sequence cross-over, and the dark-phase run, which re-tested the same mice, is not an independent replication. The experimental unit was the mouse in the single-housed runs and the cage in the pair-housed run, where cage-mates received the same sequence and their values were averaged to give one observation per cage. The similarity between cage-mates’ distance travelled in each window is given as an intraclass correlation coefficient and design effect in Table S2.

For each measure and window, the treatment effect was the period-adjusted cross-over estimate, the difference between the active compound and vehicle within each mouse or cage, corrected for any difference between the first and second dosing day. It was tested with a two-sample t test comparing the two sequence groups on each unit’s difference between its two dosing days. This t test is equivalent to testing the treatment effect in a repeated-measures ANOVA with sequence as a between-subject factor, so no separate ANOVA was run. Effects were estimated from the post-dose windows without subtracting pre-dose activity, and are reported as differences with 95 % confidence intervals and as d_z, the mean paired difference divided by its standard deviation.

Post-dose p values were adjusted across the six windows of each measure in each run by Holm’s procedure, which controls the familywise error rate (Holm, 1979), so that the probability of any false-positive window in a measure’s time course is ≤ 5 %. Benjamini–Hochberg adjustment, which controls the false discovery rate (Benjamini and Hochberg, 1995), is reported as a sensitivity analysis, as q in Tables S3 to S6. Confidence intervals are not adjusted for multiplicity. For the pair-housed cross-overs, the effect detectable with 80 % power at a two-sided 5 % level was approximated from the observed variability in each window, to help interpret the haloperidol result (Tables S3 and S4).

The pre-dose window served as a design check and was tested without adjustment. Its stability was tested by fitting a least-squares slope for each mouse or cage over the 45 min before dosing and testing the slopes against zero. The sequence groups were compared in the first period’s pre-dose window, before either dose, with a Welch t test (Table S7). Paired t tests and Wilcoxon signed-rank tests were run as checks on the cross-over test, the latter without assuming normally distributed differences, and period and carryover effects were tested as diagnostics (Supplementary methods). To see whether the findings held at the group size of Lundbeck’s routine assay, the analysis was repeated in a seeded random subset of 12 of the 16 mice (Supplementary results).

The analysis was specified after the runs had been recorded and after Lundbeck’s own analysis of the study, and no protocol was registered. Analyses were run in Python 3.13 with NumPy 2.5.2, pandas 3.0.5 and SciPy 1.18.1.

### 2.7. Data quality and missing-data rules

Missing values were not imputed. For each measure, a mouse or cage entered a treatment comparison only when every 5-minute bin of the window had a value on both dosing days, and in the pair-housed run this applied to both cage-mates. A bin had no value when the recording had a gap, and for time in the front zone also when the mouse spent no time in the front or back columns. Bins with only partial recording, including interruptions around handling and injection, were kept when a value existed (Supplementary methods, “Partial recording coverage”). The number of mice or cages in each comparison, which can be lower for time in the front zone, is given with each estimate in Tables S3 to S6.

In the pair-housed run, three cages were excluded because one mouse in each lost its RFID transponder, which affected the data from both mice in the cage. In two cages the transponder had fallen out by the start of the recording, and in the third on the day after the first amphetamine dose. Data were available for 26 of the 32 mice in 13 cages, with 7 cages in one sequence group and 6 in the other. In the light-phase run, a gap in the recording at the time of dosing left one mouse without a value in its first post-dose bin on one dosing day. In the dark-phase run, two cages were not connected for about two hours immediately after the amphetamine dose on the first dosing day, leaving recordings from 14 mice in the amphetamine arm during that period.

## 3. Results

### 3.1. System outputs and data quality

TrackPaw recorded every cage continuously through all three runs, and the only gaps were the losses described in Section 2.7. Data from 26 of the 32 pair-housed mice and from all 16 mice in each single-housed run entered the analysis. Identification was checked against video per mouse, each video track matched to a transponder. Agreement per mouse was weaker with cage-mates than alone: the spread of 5-minute distance ratios was ±10.9 % and ±15.6 % with two and three mice per cage, against ±6.3 % with one, and time in the front zone differed from video by a mean absolute 5.6 and 6.1 percentage points per minute, against 3.1 (Supplementary results).

TrackPaw also estimated each mouse’s body weight once a day. On the two mornings of each run when the mice were weighed, the estimate was 0.42 g (1.7 %) lower than the scale weight in the light-phase run (95 % CI 0.12 to 0.73 g) and 0.29 g (1.1 %) higher in the dark-phase run (95 % CI 0.06 to 0.52 g). The 95 % limits of agreement were −1.94 to +1.09 g and −0.70 to +1.29 g across the 16 cages of each run. The direction of the difference follows the time of weighing: TrackPaw’s weight readings were highest after the mice’s active phase and lowest before it, and the system reports a daily median, so the light-phase weighings, near the peak, were above the estimate, and the dark-phase weighings, near the trough, below it (Supplementary results).

### 3.2. Agreement with video

Total distance agreed with video within 2 % and the pooled front-zone share within one percentage point. Over 554 animal-minutes from 11 mice in ten recording sessions, TrackPaw recorded 98.4 % of the aggregate video distance (Figure 3a to c). The pooled ratio was 98.1 %, 98.7 % and 98.2 % with one, two and three mice per cage, and it ranged from 95.4 % to 102.7 % between recording sessions (Figure 3d).

**Figure 3.**
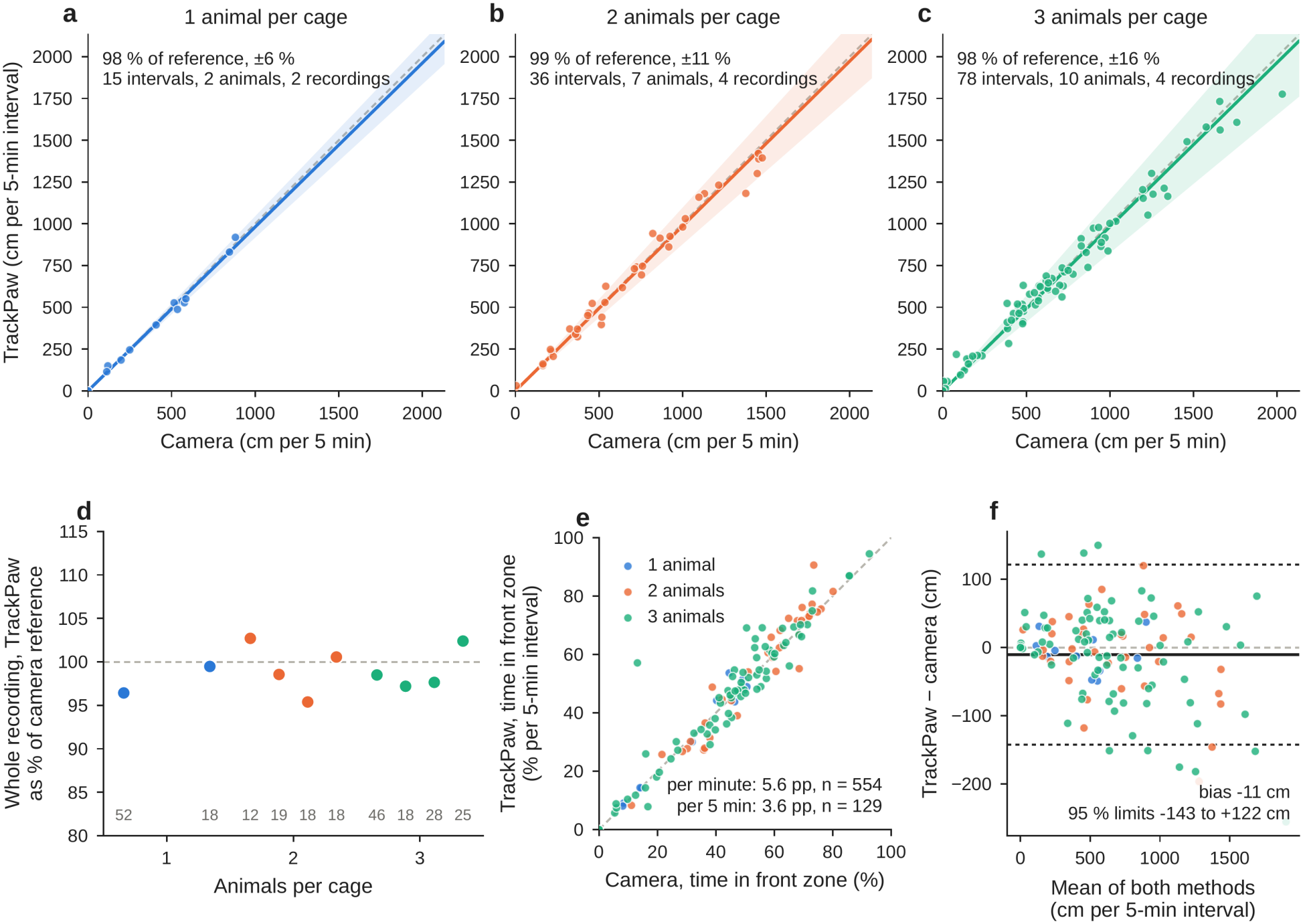
Distance travelled and time in the front zone against overhead video. (a to c) TrackPaw distance against video distance per 5-minute bin for each mouse, by number of mice per cage. The solid line is the pooled ratio and the dashed line is identity. The band shows the spread of bin ratios, weighted by video distance. (d) Pooled ratio per recording session; the number under each point is the most video minutes analysed for one mouse in that session. (e) RFID-derived time in the front zone against video-tracked position per 5-minute bin for each mouse, coloured by number of mice per cage. (f) TrackPaw minus video distance against their mean per 5-minute bin for each mouse; the solid line shows the mean difference and the dashed lines the repeated-measures 95 % limits of agreement (Bland and Altman, 1999). All panels use the same video minutes from ten recording sessions and 11 mice.

Agreement was weaker for single 5-minute bins. Across the 129 bins, with a mean video distance of 641 cm per bin, the mean absolute difference was 48.1 cm. TrackPaw read 10.5 cm less than video on average, with 95 % limits of agreement from −143 to +122 cm (Figure 3f; Supplementary Fig. S1). For the 116 bins with more than 100 cm of video distance, the median absolute difference was 6.1 % of the video value, and most of the larger differences were in the most active bins. Differences in either direction in single bins therefore largely offset each other when the bins were summed. Supplementary Fig. S2 shows every recording by both methods.

Time in the front zone differed from video by a mean absolute 5.6 percentage points per minute across all mice and 3.6 percentage points per 5-minute bin, with a bias of +1.0 percentage point (Figure 3e). The pooled front-zone share was 42.2 % from video and 42.9 % from TrackPaw.

### 3.3. Amphetamine response in single-housed mice in the light phase

Amphetamine-induced hyperlocomotion was detected in the home cage: all three measures increased in every post-dose window through 180 min. In the single-housed run, the 16 mice had received single-dose amphetamine and haloperidol five weeks earlier (in the pair-housed run). Before dosing in the single-housed run, no difference in activity was detected between the amphetamine and vehicle days on any measure (Table S5), and activity showed no systematic trend (Supplementary Fig. S3a). After handling and vehicle injection, activity rose sharply and returned towards its pre-dose level by 90 min (Figure 4a; Supplementary results).

**Figure 4.**
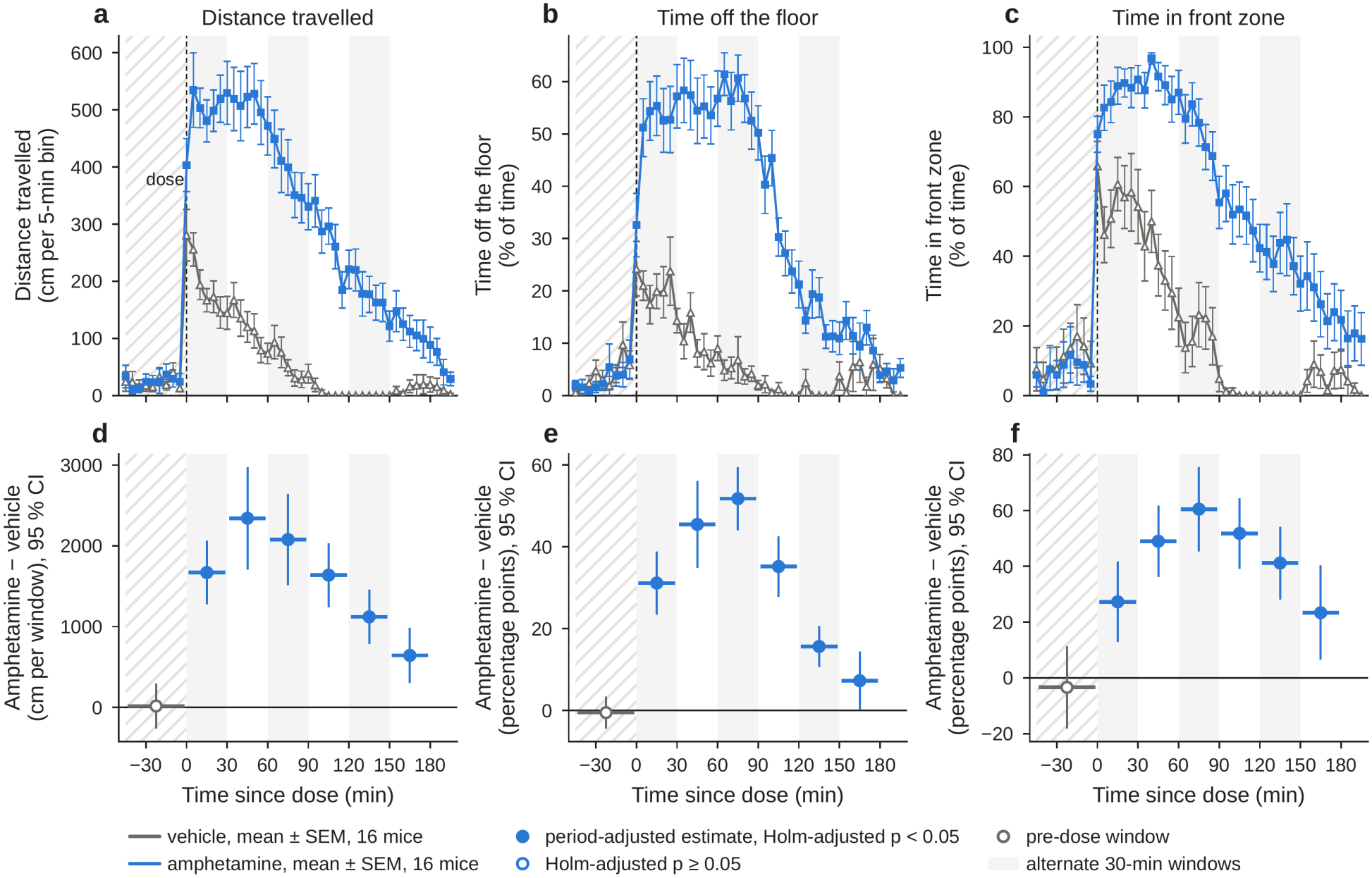
Amphetamine response in single-housed mice in the light phase. (a to c) Mean ± SEM per 5-minute bin for vehicle and amphetamine, 16 mice each receiving both treatments, from −45 to 195 min. The vertical line marks dosing. (d to f) The period-adjusted treatment effect for each 30-minute window with its 95 % confidence interval. Filled markers indicate Holm-adjusted p < 0.05 across the six post-dose windows. The grey marker shows the difference before dosing. A few bins and early windows rest on 15 mice where a value was missing (Table S5). Distance travelled (a, d), time off the floor (b, e) and time in the front zone (c, f).

Distance travelled differed from vehicle in every window (Holm-adjusted p ≤ 0.0013; Figure 4a and d; Table S5). The difference peaked at 2 342 cm per mouse (95 % CI 1 707 to 2 977) at 30 to 60 min and was still 644 cm (299 to 989) at 150 to 180 min. Time off the floor and time in the front zone peaked at 60 to 90 min at 52 and 61 percentage points above vehicle, respectively (Figure 4b, c, e and f). By 150 to 180 min differences had decreased to 7.3 and 23.4 percentage points, respectively, still significant after Holm adjustment (p = 0.048 and 0.010). Day effects and carryover checks for this run are reported in the Supplementary results.

Historical records from Lundbeck’s routine beam-break assay confirmed that the same dose and route produce the expected response in the conventional assay (Supplementary results). Since the systems were used in different mice and under different protocols, the historical records were not suitable to assess agreement between the systems or their relative sensitivity.

### 3.4. Generalization to pair housing and the dark phase

The increase in distance travelled was detected through 120 min in pair-housed mice in the light phase and in single-housed mice in the dark phase, against 180 min in the reference experiment, single-housed mice in the light phase.

In pair-housed mice in the light phase, distance travelled differed from vehicle in every window from 0 to 120 min (Holm-adjusted p ≤ 0.019; Figure 5a and c; Table S3). The difference peaked at 1 641 cm per mouse (95 % CI 1 028 to 2 254) at 30 to 60 min and was still 788 cm (526 to 1 049) at 90 to 120 min. Time off the floor increased through 150 min and time in the front zone through 120 min. Activity was declining before dosing on all four dosing days of this run, whose pre-dose window began shortly after lights on, and no difference between the amphetamine and vehicle days was detected in that window (Supplementary results).

**Figure 5.**
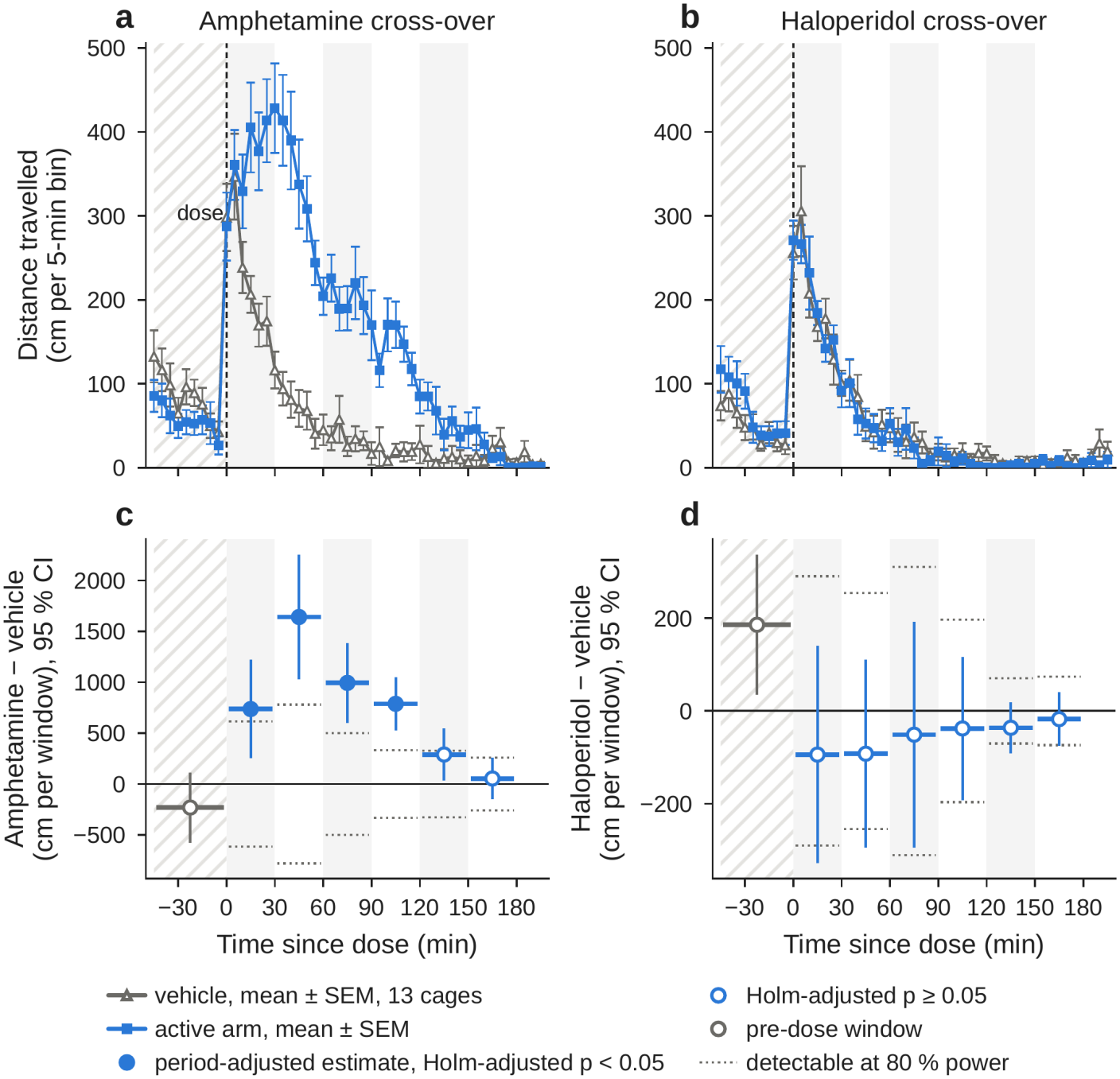
Pair-housed mice in the light phase: amphetamine and haloperidol cross-overs, distance travelled. (a, b) Mean ± SEM per 5-minute bin for vehicle and the active compound, 13 cages of two mice each receiving both treatments in each cross-over, from −45 to 195 min. The vertical line marks dosing. (c, d) The period-adjusted treatment effect for each 30-minute window with its 95 % confidence interval. Filled markers indicate Holm-adjusted p < 0.05 across the six post-dose windows. The grey marker shows the difference before dosing. Dotted lines mark the approximate effect detectable at 80 % power and a two-sided 5 % level, using a normal approximation. The haloperidol cross-over’s first two windows are based on 11 and 12 cages, and every other window on all 13 (Tables S3 and S4). The amphetamine cross-over (a, c) and the haloperidol cross-over (b, d).

In the dark phase, the same 16 single-housed mice were more active before dosing, and vehicle activity stayed high after injection. Pre-dose vehicle activity was 85 cm per bin, against 22.5 cm in the single-housed light-phase run, and was rising (Supplementary results). After the response to handling and injection, it stayed at about 100 cm per bin for the rest of the three hours (Figure 6a). Distance travelled differed from vehicle through 120 min (Figure 6a and d; Table S6). The difference peaked at 3 751 cm per mouse (95 % CI 3 083 to 4 419) at 30 to 60 min and was 602 cm (146 to 1 057, Holm-adjusted p = 0.042) at 90 to 120 min. In both subsequent windows, the confidence intervals included zero. Time off the floor differed through 60 min and time in the front zone only in the first window (Figure 6b, c, e and f). The shorter period of detected differences coincided with higher vehicle activity.

**Figure 6.**
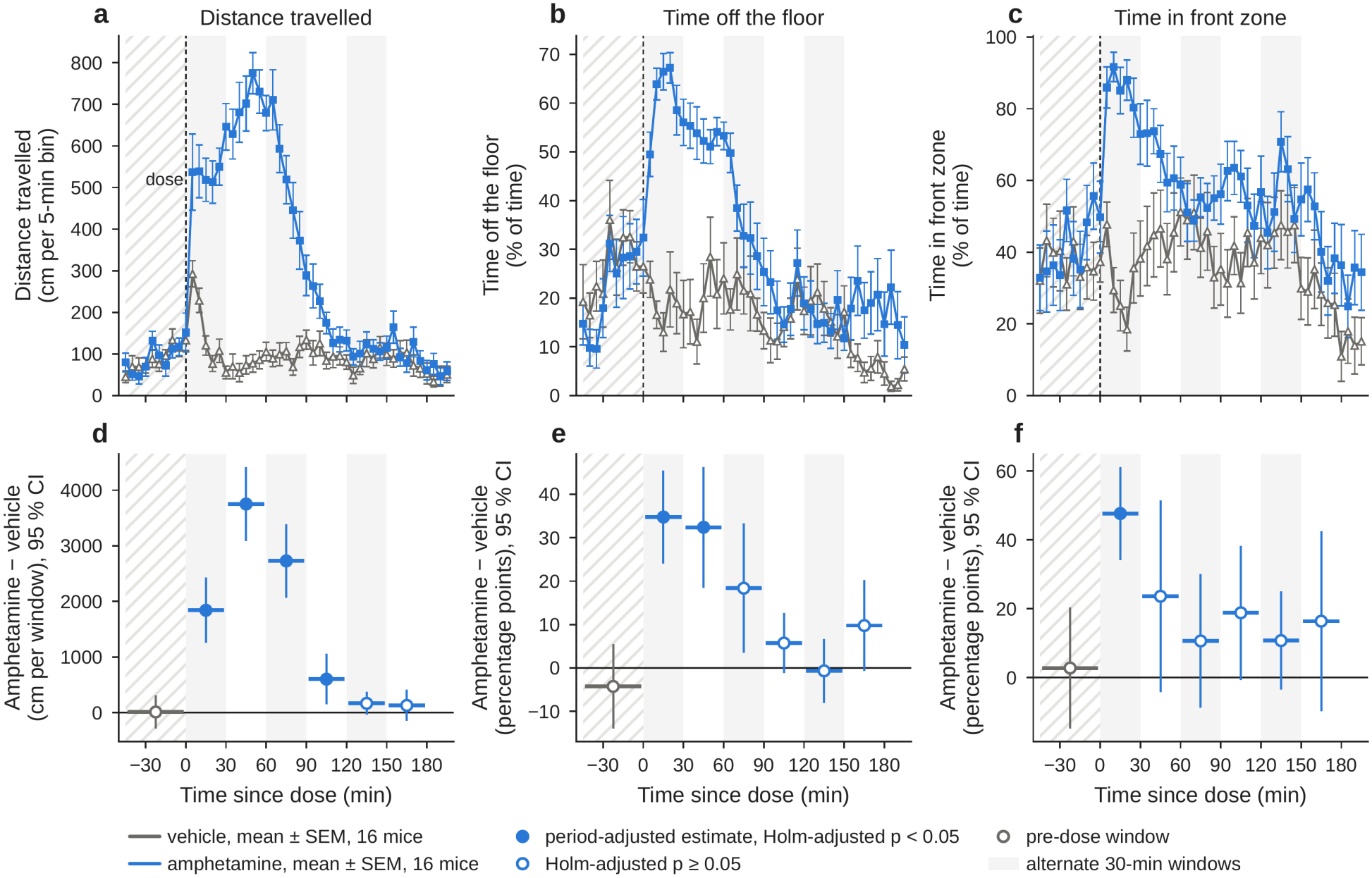
Amphetamine response in single-housed mice in the dark phase, the same 16 mice as in Figure 4, with the same panel layout. (a to c) Mean ± SEM per 5-minute bin for vehicle and amphetamine, 16 mice each receiving both treatments, from −45 to 195 min. The vertical line marks dosing. (d to f) The period-adjusted treatment effect for each 30-minute window with its 95 % confidence interval; filled markers indicate Holm-adjusted p < 0.05 across the six post-dose windows. A recording gap on the first dosing day left 14 mice in the amphetamine arm from 0 to 120 min (Section 2.7), and time in the front zone rests on 13 to 15 mice in every window but 120 to 150 min. Distance travelled (a, d), time off the floor (b, e) and time in the front zone (c, f).

No difference in pre-dose activity was detected between the amphetamine and vehicle days (Table S6), but the carryover check, which sums each mouse’s pre-dose distance over both dosing days, detected a difference between the sequence groups (Supplementary results).

### 3.5. Exploratory test of reduced activity with haloperidol

The pair-housed run also tested whether reduced activity was detected: six days after the amphetamine cross-over, the same mice received haloperidol in the light phase. No difference from vehicle was detected on any measure (Holm-adjusted p = 1.00 in every window; Figure 5b and d; Table S4). Distance estimates ranged from −18 to −94 cm per window, all with confidence intervals including zero. Vehicle distance fell from 1 244 cm in the first window to 45 cm in the last. The decrease detectable with 80 % power was 23 % of vehicle distance in the first window and 59 % at 30 to 60 min. From 60 min onwards, even a complete loss of movement would have fallen below this threshold. The first window, which held the most movement, also contained the response to handling and injection. Pre-dose activity was higher on the haloperidol days than on the vehicle days, mostly early in the window, and no difference was detected in the last 15 min before dosing (Table S8; Supplementary results). Under these conditions, the test could not show whether reduced activity following haloperidol treatment is detected (Supplementary results).

## 4. Discussion

In this study, the TrackPaw home-cage system agreed with video to within 2 % for total distance, and the amphetamine response was detected in three runs (single-housed mice in the light phase, single-housed mice in the dark phase, and pair-housed mice in the light phase) without moving the mice to a test cage. Agreement was closer for total distance than for single 5-minute bins. The haloperidol test was inconclusive because, in the light phase, vehicle activity was too low after the first hour for a decrease to be detected.

### 4.1. Aggregate distance agrees with video; single 5-minute intervals carry larger error

The aggregate distance measured in the TrackPaw home-cage system was within 2 % of video reference data overall and within 5 % in every recording session. Single 5-minute bins carried larger error, but differences in either direction largely offset each other when bins are summed. Random error in single bins adds to the variation between mice and is therefore reflected in the confidence intervals. A proportional error shared by both treatments is not reflected in the confidence intervals, and would scale each effect by the session ratios (95.4 to 102.7 %; Figure 3d): the smallest detected single-housed light-phase effect, 644 cm, would become 627 to 675 cm, well within its confidence interval of 299 to 989 cm (Supplementary results). Whether both treatments share the same proportional error was not tested. The conditions under which this agreement was measured, and what they leave untested, are set out in Section 4.4.

The daily body-weight estimate was within 1 to 2 % of manual weighing on average, but only morning weighings of single-housed males were available, so a future study will compare it with time-matched scale weights in group-housed cages.

### 4.2. The amphetamine effect was detected in every run; the haloperidol test was inconclusive

Amphetamine produced a large and sustained increase in distance travelled in all three runs, with increases in time off the floor and time in the front zone. Because recording was continuous, the amphetamine response could be read against the vehicle response to handling and injection in the same mice. In the single-housed light-phase run, vehicle activity rose sharply after injection and returned towards its pre-dose level by 90 min, while the amphetamine response was still detected at 180 min. In the dark phase, vehicle-treated mice stayed active after the injection response, and the treatment difference was detected for 120 min. The detection windows therefore describe the difference between treatments under each condition, not the duration of amphetamine action.

In the single-housed light-phase run, amphetamine-treated mice spent more than half of the 60 to 90 min window off the floor on average. Movement during these periods does not count as distance, so time off the floor is needed to interpret locomotion in an enriched cage. Without the shelf, time off the floor would equal climbing, since a mouse off the floor could only be on the lid or the food hopper, and it could then be compared with observer-scored climbing, as for video-based behaviour-recognition systems (Roughan et al., 2009; Jhuang et al., 2010).

The haloperidol result leaves detection of reduced activity unresolved. Testing took place in the light phase, when mice are normally less active (Valentinuzzi et al., 2000), and vehicle activity declined to a level that left little movement to suppress. The most active window was immediately after handling and injection. Changing the distance threshold from 25 mm to values between 10 and 50 mm did not materially alter the haloperidol estimates relative to vehicle activity (Supplementary results). An activity-reducing challenge during the dark phase would provide a more informative test of reduced spontaneous activity, and haloperidol given against amphetamine-induced hyperlocomotion would test reversal, a separate pharmacological question.

### 4.3. The choice between home-cage and test-cage recording depends on the scientific question

The contrast in this study is between recording in the home cage and recording after transfer to a test cage. In the historical light-phase records, saline-treated activity was still declining when the dose was given, 90 min after placement, and continued to decline afterwards (Supplementary Fig. S3b and Supplementary Fig. S4a). No such trend was detected before dosing in the single-housed light-phase home-cage run (Supplementary Fig. S3a). No cage change was made during the home-cage recordings, so the effect of the transfer itself was not measured. The two settings can suit different scientific questions. A novel test cage is likely the more useful choice for studies of novel-environment activity or of sedative effects in the light phase, where vehicle-treated animals need to be active. A home cage records activity before dosing in the same cage, can record pair-housed animals and allows observation over days, and it allows animals to be matched on pre-dose activity when they are allocated to treatment groups. Pre-dose activity in the home cage was not always stable either. It was still declining shortly after lights on in the pair-housed run and rising in the dark phase, so the time of dosing relative to the light cycle matters in both settings. A formal comparison of the two systems would require a common study design (Robinson and Riedel, 2014), and a claim of equivalence would require a pre-specified margin and an appropriate test (Lauzon and Caffo, 2009).

### 4.4. Limitations

The agreement with video was measured under narrower conditions than the pharmacology, and three of them limit how far it extends. First, the same recordings had informed software development, so the comparison is a technical evaluation, and agreement on recordings not used in development remains to be shown. Second, the mice entered the cage for each recording without habituation and were mostly very active. The video bins spanned 0 to 2 031 cm, but only 13 of 129 were below 100 cm, the range in which vehicle-treated mice spent much of the single-housed light-phase run (22.5 cm per bin before dosing and 38 cm by 90 min), so agreement at low activity rests on few bins. Third, the recordings were of female mice in a cage without nesting material, food hopper or water bottle, whereas the pharmacology used males in enriched cages, and only two single-housed mice contributed (70 animal-minutes).

The runs differed in more than housing and light phase. The pair-housed run was the first amphetamine exposure, in mice of about 6 weeks of age; the single-housed light-phase run followed amphetamine and haloperidol, at about 11 weeks of age; and the dark-phase run was a third amphetamine cross-over, at about 20 weeks of age. Previous exposure can itself alter the locomotor response to amphetamine (Alvarez et al., 2006). The runs therefore show that the response was detected again in the same animals, but they do not isolate the effects of housing or light phase. The larger response in single-housed mice cannot be attributed to housing alone, also because the pair-housed run measured two mice sharing one floor. Single housing was used to match the routine assay, but isolation can itself alter activity, so the single-housed runs describe the response under that condition.

In the pair-housed run, inference was at cage level. When cage-mates’ tracks cross, the system cannot always tell their movements apart. Individual distances were compared with video for up to three mice per cage. However, this was in a cage without a shelf, lid or food hopper to climb on and without drug treatment, so individual accuracy with cage-mates in enriched cages and after drug treatment remains to be established. In the dark-phase run, the sequence groups’ pre-dose distance differed over the two periods (carryover check p = 0.022; Supplementary results), so a persistent treatment effect cannot be separated from a general group difference. Continuous recording allows future studies to match groups on baseline activity prior to compound testing. Only males were tested, with one amphetamine dose and one haloperidol dose, and the analysis was specified after the data were recorded. Finally, the historical beam-break records come from other mice and other years, so they establish neither agreement nor relative sensitivity between the systems.

Home-cage recording may also support refinement by avoiding transfer and allowing longer observation (Richter, 2020; Voikar and Gaburro, 2020), but this study analysed only the periods around dosing, and welfare, stress and longer-term outcomes were not assessed.

## 5. Conclusions

Under the evaluated conditions, TrackPaw, a force-sensing home cage with RFID, measured floor distance within 2 % of synchronized video in aggregate, with larger error in single 5-minute intervals. It robustly detected amphetamine-induced hyperlocomotion in pair-housed mice in the light phase and in single-housed mice in the light and dark phases. By measuring in the home cage, it avoids transfer to an unfamiliar test environment and records activity before and after dosing under the same conditions. Whether it detects reduced activity remains to be tested, preferably in the active phase.

## CRediT authorship contribution statement

Christian Spang Pedersen: Investigation, Methodology, Resources, Data curation, Writing – review and editing. Kim Fejgin: Conceptualization, Investigation, Supervision, Writing – review and editing. Tina Brønnum Pedersen: Resources, Project administration, Supervision, Writing – review and editing. Valeriia Bondarenko: Resources, Supervision, Writing – review and editing. David Rådberg: Software, Methodology, Investigation, Validation, Writing – review and editing. Erik Gerdtsson: Conceptualization, Methodology, Software, Formal analysis, Data curation, Validation, Visualization, Writing – review and editing. Liza Tchapanova Albrektson: Conceptualization, Resources, Project administration, Funding acquisition, Writing – review and editing. François Gastambide: Funding acquisition, Supervision, Writing – review and editing.

## Data availability

The per-mouse 5-minute data of the three home-cage runs, the camera-comparison data, the historical beam-break records and the body-weight data are deposited in Zenodo (https://doi.org/10.5281/zenodo.25012304). The code used for the statistical analyses and figures is available from the corresponding author on request. The proprietary signal-processing software that derives the three measures from the raw force recordings is not deposited, for reasons of commercial confidentiality.

## Declaration of generative AI and AI-assisted technologies in the manuscript preparation process

During the preparation of this work the authors used large language model assistants (Claude, Anthropic; Codex, OpenAI) in order to improve the readability and language of the manuscript. After using these tools, the authors reviewed and edited the content as needed and take full responsibility for the content of the published article.

## Acknowledgements

We thank Truly Labs, Lund, Sweden, for hosting the video-reference recordings, and the animal facility staff of H. Lundbeck A/S for the care of the animals during the home-cage studies.

