## Supplements for "Technical and pharmacological evaluation of an RFID-enabled force-sensing home-cage system for mice"

#### Supplementary material

##### Supplementary methods

**Historical beam-break records.** The routine assay uses a custom beam-break system with its interface software (Ellegaard Systems A/S, Faaborg, Denmark). The test cage is a standard Makrolon type III low cage, empty, without bedding or other items, fitted with 8 photobeams 5 cm apart across one axis of the cage. A mouse is placed in it alone, and horizontal activity is recorded as counts per 5-minute bin from interruptions of consecutive beams. A repeated interruption of the same beam, as in tremor or stereotypy, is not counted, so the effective resolution is about 10 cm. The mice were male C57BL/6JCrl (Charles River, Germany), ordered at 17 to 20 g (about 5 weeks of age) and 22 ± 2 g (nominal) at testing. They were handled by the tail in the 2017 to 2021 studies and with a tunnel in the 2025 studies, except for placement in the test cage and dosing.

The light-phase records comprised 69 saline and 68 amphetamine tests from seven studies between January 2017 and March 2021, selected by the Lundbeck authors for a protocol compatible with the home-cage experiments, with lights on from 06:00 to 18:00. Each mouse was placed in the test cage 90 min before d-amphetamine (2.0 mg base/kg) or saline, given subcutaneously at 10 ml/kg, and received an injection of the vehicle of the study’s test compound 30 min before that dose. For each injection the mouse was taken out of the test cage and returned while recording continued, so the first post-dose bin includes handling and injection, as in the home-cage runs. Recording ran from placement to 90 min after the dose, when the protocol ended.

The dark-phase records comprised 33 saline and 47 amphetamine tests from three studies in 2025, contributing 16, 8 and 9 saline and 15, 16 and 16 amphetamine tests. The mice had been kept on a reversed light/dark cycle, with lights off from 06:00 to 18:00, for at least 14 days before testing. Each was placed in the test cage 150 min before the dose, with the vehicle injection 30 min before it, and was recorded to 200 min after dosing, covering all six post-dose windows. The records analysed here begin 65 min before the dose.

The source data label each bin by its end minute, and the bins were relabelled by their start so that both systems use the same 30-minute windows. The records were used descriptively. No statistic of agreement between the systems was computed, and counts were kept in their original units because a validated conversion to centimetres was not available.

**Time off the floor.** Change points in the summed force on the floor divide the recording into segments. The load in each segment is compared with the load in recent segments in which every mouse’s tag was read, and this sets how many mice can be off the floor. A mouse is classified as off the floor in a segment when the load allows it and its tag was not read during the segment.

**Partial recording coverage.** Pharmacology bins were retained when a measured value was available, without a minimum recording-duration threshold within the bin. Distance was the recorded total, without extrapolation to five minutes; time off the floor used recorded time as its denominator, and time in the front zone used recorded front plus back time. The requirement for every bin in an analysis window therefore checked the presence of values, not uninterrupted recording. Five-minute time-course plots used the available values at each bin, whereas treatment comparisons required complete windows on both dosing days.

**Video reference.** The reference trajectory was filtered the way the measure counts distance, with 500 ms smoothing, a 25 mm minimum step and a 100 ms maximum gap. Each video identity was matched to an RFID transponder before analysis. Animal-minutes were matched by video recording, RFID transponder and UTC minute. A minute was eligible when finite video positions spanned its duration, with positions within 100 ms of each boundary and no internal gap exceeding three nominal camera-frame periods, approximately 100 ms at 30 frames/s. Internal continuity was assessed from the camera exposure counter, allowing a numerical tolerance of 0.01 frame periods, because host receipt timestamps can contain delays followed by bursts of queued frames. The clock alignment (Section 2.3) and the distance filter described above were applied unchanged. The TrackPaw session also had to cover the full minute. Minutes with no counted camera movement were assigned zero reference distance, and minutes with an undefined front-zone fraction from either method were excluded from both main comparisons. The selected minutes were summed within UTC five-minute bins separately for each video recording and mouse, with front-zone fractions calculated from the summed front and back times. Of the 554 shared animal-minutes, 70 were from 2 single-housed mice; the rest were from two or three mice per cage.

The limits of agreement in Figure 3f are the mean difference ± 1.96 times a standard deviation that adds the within-animal and between-animal variance of the differences from a one-way random-effects split by animal (Bland and Altman, 1999). The spread around the aggregate ratio is the spread of individual bin ratios, weighted by reference distance so that bins with more movement contribute more. Relative differences were summarized for bins with more than 100 cm of reference movement to avoid percentages dominated by a small denominator. The cluster bootstrap draws 10 000 resamples of whole mice, or of whole recording sessions, with replacement (NumPy PCG64, seed 20260916) and takes the 2.5th and 97.5th percentiles of the resampled mean difference.

**Cross-over statistics.** The period-adjusted t test described in Section 2.6 is equivalent to a mixed model with the experimental unit as a random effect (Wang and Goonewardene, 2004). With balanced sequences, its point estimate equals the paired mean difference, while its standard error accounts for period. In a mixed-design analysis of variance with treatment as the within-subject factor and sequence as the between-subject factor, the treatment test has $F = t^2$, with 1 and 14 degrees of freedom when all 16 mice contribute. The period test is the sequence-by-treatment interaction. The period effect was estimated from the sequence groups’ period differences and tested using the pooled variance of the treatment term. Carryover was assessed by comparing within-mouse sums between sequences using the Hills–Armitage test. Both tests were used as diagnostics. As a sensitivity analysis, p values were also adjusted across the six post-dose windows of each measure by the Benjamini–Hochberg procedure and reported as q. The detectable effect is (1.96 + 0.8416) times the standard error of the treatment estimate, a normal approximation that uses the observed variability and does not account for the finite degrees of freedom of the t test or for multiple comparisons. The sensitivity subset of 12 mice was drawn once from the roster with a seeded random generator (NumPy PCG64, seed 20260527). The response to handling and injection was tested by comparing each vehicle-treated mouse’s mean distance per 5-minute bin over the pre-dose window with its mean over the first ten minutes after dosing, using the Wilcoxon signed-rank test.

For the descriptive comparison with the historical records, standardized effects (Hedges’ g) describe the difference between amphetamine and vehicle relative to the variation between mice in each 30-minute window (Supplementary Fig. S5). They were calculated within each historical study, across the pooled historical tests and for the home-cage runs. For this calculation, the TrackPaw measurements under amphetamine and vehicle were treated as two groups without using the within-mouse pairing; the primary analysis kept the cross-over design. These effects summarize the response within each dataset and do not compare the sensitivity of the systems, which were tested under different conditions.

**Distance threshold.** To test whether the 25 mm threshold affected the haloperidol result, the distance threshold was set to 10, 15, 20, 35 and 50 mm in turn and the pair-housed run was reprocessed at each.

**Processing provenance.** All recordings were processed with one fixed build of corealgo v6. Each exported data file contains 5-minute bins per mouse and a record of the software version and processing settings. The historical beam-break records were exported from Lundbeck’s source workbook by a procedure that checked that every window total reproduced the sums in that workbook.

**Body-weight estimate.** Daily body weight was estimated from animal-specific weight observations obtained from the same force signals as the activity measures. One value, in grams, was calculated as the median of qualifying observations within each reporting day, from 18:00 to 18:00 local time, when at least 100 observations were available. This daily summary does not represent body weight at a particular time or a continuous body-weight measurement. Body weight was not included in the pharmacological analyses.

**Body weight against scale measurements.** Each mouse was weighed on two mornings per run: 27 and 29 May 2026 in the light-phase run, between 07:44 and 08:12, and 28 and 31 July 2026 in the dark-phase run, at recorded times of 09:24 and 06:39. The primary comparison paired each weighing with the daily estimate of the reporting day that contained it. The 95 % confidence interval of the mean difference was calculated from the t distribution with the mouse as the unit of analysis, using the 16 per-mouse mean differences (15 degrees of freedom). A sensitivity analysis also included the days between weighings: reference weights were interpolated between recorded weighings to the reporting-day midpoint, 06:00, and a comparison was kept only when an actual weighing fell within one day of that midpoint. All days meeting the metric’s observation-count rule were retained, including the final light-phase day with a shortened recording. Agreement was summarized by the mean difference and 95 % limits of agreement accounting for repeated measurements within mice (Bland and Altman, 1999).

To examine the timing of the reference measurements, each qualifying floor observation was expressed as its deviation from the daily estimate for the same mouse. The median deviation was calculated for each animal-day-hour cell containing at least 10 observations, then across cells for each clock hour. Profiles were derived from days without dosing only, comprising 112 animal-days in the light-phase run and 144 in the dark-phase run. The predicted daily-to-scale offset for each weighing was the negative of the profile at that weighing’s recorded time, interpolated between hour centres. The profile was an exploratory description of contributing observations, not a separate hourly body-weight metric.

#### Supplementary results

**Video agreement and coverage.** Of 628 candidate animal-minutes with video positions, 555 met the coverage criteria. The other 73 did not span the minute within the boundary tolerance; no additional minutes were excluded by the camera exposure-gap criterion or the TrackPaw session boundaries. One eligible minute had an undefined TrackPaw front-zone fraction (no time recorded in the front or back columns), leaving 554 minutes for both main comparisons. These contributed 15 five-minute bins with one mouse per cage, 36 with two and 78 with three. The reference-distance-weighted spread around the aggregate distance ratio was ±13.9 % across bins, and ±6.3 %, ±10.9 % and ±15.6 % with one, two and three mice per cage, respectively. Across the 80 bins containing five selected minutes, the aggregate ratio was 98.9 % with a spread of ±12.4 %; across the 49 partial bins it was 97.1 % ±17.0 %. The 95 % bootstrap interval for the mean distance difference was −20 to −2 cm when whole recording sessions were resampled and −28 to +3 cm when whole mice were resampled. The ordinary limits of agreement, treating the 129 bins as independent, were −142 to +121 cm, close to the repeated-measures limits of −143 to +122 cm. For the 116 bins with reference distance above 100 cm, the median absolute difference was 6.1 % of the reference.

Seventy-six shared minutes had zero reference distance under the distance filter. TrackPaw reported zero distance in 58 of these and positive distance in 18, with a mean of 2.1 cm across all 76 minutes and a maximum of 30.3 cm. Retaining the one otherwise eligible minute with an undefined front-zone estimate gave an aggregate distance ratio of 98.4 % over 555 minutes, the same rounded value as the main analysis.

For time in the front zone, the per-minute mean absolute differences were 3.1, 5.6 and 6.1 percentage points with one, two and three mice per cage, respectively. The pooled front-zone shares were 42.2 % from video and 42.9 % from TrackPaw, differing by less than one percentage point at each group size.

**Sensitivity to the statistical analysis.** With Benjamini–Hochberg adjustment in place of Holm adjustment, two further windows were detected, each at the end of a response: distance in the pair-housed amphetamine cross-over at 120 to 150 min ($q = 0.037$, Holm-adjusted $p = 0.062$; Table S3) and time off the floor in the dark-phase run at 60 to 90 min ($q = 0.040$, Holm-adjusted $p = 0.079$; Table S6). No window detected under Holm adjustment was lost under Benjamini–Hochberg adjustment. After Holm adjustment, the paired t test and the Wilcoxon signed-rank test, which ignore the period effect, each classified 69 of the 72 post-dose windows the same as the cross-over test; the windows that differed were at the end of a response, and neither check detected dark-phase distance at 90 to 120 min (Holm-adjusted $p = 0.051$ and 0.061). In each single-housed run, analysis of the seeded 12-mouse subset gave the same direction as the full sample for every measure and window, and the same significance under Holm’s procedure in all but one window: dark-phase time off the floor at 60 to 90 min, detected in the subset and not in the full sample.

**Response to handling and vehicle injection.** In the single-housed light-phase run, vehicle activity increased from 22.5 cm per 5-minute bin before dosing to 268 cm per bin over the first ten minutes after dosing (11.9-fold, Wilcoxon $p < 0.0001$) and fell to 38 cm per bin by 90 min (Figure 4a). In the dark-phase run, vehicle activity increased 2.5-fold over its pre-dose level of 85 cm per bin (Wilcoxon $p = 0.0002$) and then stayed at about 100 cm per bin for the rest of the three hours (Figure 6a).

**Day effects and carryover in the single-housed light-phase run.** The two dosing days differed on time off the floor, in both treatment arms alike. The estimated day effect was −11.2 percentage points (−21.9 to −0.6, $p = 0.040$) at 30 to 60 min and −8.8 percentage points (−16.6 to −1.0, $p = 0.029$) at 60 to 90 min. Time in the front zone showed a day effect of −14.6 percentage points (−29.0 to −0.2, $p = 0.048$) at 0 to 30 min. No day effect was detected for distance travelled in any window. A day effect shared by both treatment sequences is accounted for in the treatment estimate. No carryover check reached $p < 0.05$ in the 16 mice.

**Activity before dosing in the single-housed light-phase run.** The per-animal slopes over the 45 min before dosing were +0.09 and +0.24 cm per minute in the two treatment conditions ($p = 0.87$ and 0.58, Supplementary Fig. S3a). The pre-dose window began about an hour after lights on, later than in the pair-housed run. Over the last 60 min before dosing no trend was detected either (+0.14 and +0.27 cm per minute, $p = 0.66$ and 0.44).

**Activity before dosing in the pair-housed run.** Activity was declining before dosing in all four treatment conditions. In the amphetamine cross-over’s vehicle condition, distance fell from 133 to 43 cm per 5-minute bin. Slopes across the four conditions ranged from −1.1 to −2.3 cm per minute ($p \leq 0.031$). Lights came on at 06:00 and dosing ran from 07:01 to 07:30, so the pre-dose window began about a quarter of an hour after lights on, while the mice were still settling. The pre-dose treatment contrast was 186 cm (35 to 337, $p = 0.021$) on the haloperidol days and −232 cm (−578 to 114, $p = 0.17$) on the amphetamine days (Tables S3 and S4). In both cross-overs, the difference was concentrated early in the window and was no longer detected in the last 15 min (Table S8). The first-period comparison did not detect a difference between sequence groups (Table S7). Dosing order was unchanged across days, and a similar decline occurred on the four undosed mornings. These checks did not support a stable sequence-group difference or staggered dosing as explanations for the pre-dose imbalance.

**Activity before dosing in the dark-phase run.** Vehicle activity was rising over the 45 min before dosing, with a mean per-animal slope of +1.77 cm per minute ($p = 0.038$). In the first period, before either dose, the amphetamine-first mice travelled 292 cm more than the vehicle-first mice in the pre-dose window (95 % CI −171 to 755, Welch $p = 0.20$; Table S7). Summed over both periods, however, the sequence groups’ pre-dose distance differed, which is the comparison made by the carryover check (Hills–Armitage $p = 0.022$).

**Haloperidol detection limits and arm means.** Vehicle distance fell from 1 244 cm in the first window to 45 cm in the last. Using the observed variability, the approximate decrease detectable at 80 % power was 290 cm in the first window, or 23 % of vehicle distance, and 59 % at 30 to 60 min. From 60 min onwards, even a complete loss of movement would fall below this threshold. The thresholds were 156 %, 213 %, 144 % and 165 % of vehicle distance in the four later windows. In the first window, unadjusted mean distances were 1 238 cm under haloperidol and 1

244 cm under vehicle, with a period-adjusted difference of −94 cm (Table S4). This window included the response to handling and injection, with the dose given at its start. Reprocessing with distance thresholds from 10 to 50 mm rescaled vehicle and haloperidol distances similarly, leaving the relative treatment estimates, standardized effects and detectable decreases essentially unchanged.

**Illustrative effect of shared proportional measurement error.** If both treatments shared the same proportional error, recording-session ratios of 95.4 to 102.7 % would rescale the smallest detected single-housed light-phase effect, 644 cm at 150 to 180 min, to about 627 to 675 cm. This remains within its confidence interval of 299 to 989 cm, but the assumption of shared error is untested.

**Historical beam-break responses.** d-Amphetamine at 2.0 mg base/kg increased activity in the beam-break assay in both phases (Supplementary Fig. S4). In the light-phase studies, saline activity fell from 490 counts per 5-minute bin after placement in the test cage, 90 min before the dose, to 133 before the vehicle injection 30 min before the dose and 58 in the last bin before dosing (Supplementary Fig. S3b), and it continued to decline after dosing (Supplementary Fig. S4a), consistent with habituation to the test cage. The amphetamine counts peaked in the first post-dose window, whereas the home-cage treatment effect peaked at 30 to 60 min (Supplementary Fig. S6a and b). In the dark-phase records both arms declined over the test, and the difference between them persisted to its end (Supplementary Figs. S4b and S5b).

**Daily body weight.** The primary comparison included 16 mice per run, each weighed twice, giving 32 pairs per run. Recorded scale weights ranged from 22.8 to 27.9 g in the light-phase run and from 25.4 to 30.3 g in the dark-phase run. The mean difference between the daily estimate and the scale weight was −0.42 g (−1.7 %; 95 % CI −0.73 to −0.12 g) in the light-phase run and +0.29 g (+1.1 %; 95 % CI +0.06 to +0.52 g) in the dark-phase run; both intervals exclude zero. The corresponding repeated-measures 95 % limits of agreement were −1.94 to +1.09 g and −0.70 to +1.29 g (Supplementary Fig. S7a, b). In the sensitivity analysis, which added the days between weighings (48 and 64 animal-days), the mean differences were −0.51 g (−2.0 %) and +0.33 g (+1.2 %), and the limits of agreement −1.96 to +0.93 g and −0.81 to +1.47 g. Beyond the mean difference, 95 % of single daily estimates are expected within about 1.0 to 1.5 g of the scale weight, 4 to 6 % of body weight, which would suffice for following group trends and large individual losses but not small individual changes, although the detection of change was not tested directly. The exploratory within-day profiles spanned 1.4 to 1.7 g from peak to trough and correlated at $r = 0.84$ when aligned to lights on, compared with $r = -0.53$ by clock hour (Supplementary Fig. S7c, d). At the recorded weighing times, the profiles predicted mean offsets of −0.72 g and +0.32 g in the light-phase and dark-phase runs, respectively, consistent with the direction of the observed differences and, in the dark-phase run, their magnitude. In the light-phase run both weighing days were also dosing days, on which the readings after dosing raised the daily estimate by a mean of 0.44 g (27 May) and 0.34 g (29 May); the prediction does not account for this. Subtracting the predicted offsets reduced the root-mean-square difference from 0.87 to 0.82 g and from 0.58 to 0.49 g, respectively, while leaving the spread essentially unchanged. These findings support a contribution from weighing time to the mean differences. The scale weights agreed with the profiles at both weighing times, higher than the daily estimate after lights on and lower after lights off, consistent with the daily body-weight cycle of mice weighed from the cage floor (Minematsu et al., 1991). On a feeder scale, which weighs mice only when they eat, the peak comes earlier, at the start of the dark phase (Ahloy-Dallaire et al., 2019). Whether the profiles reflect body mass at other times of day would require scale measurements at several times of day. The unadjusted results remain the primary characterization of agreement, and the adjusted results do not establish the accuracy of a continuous body-weight metric.

### Supplementary tables

**Table S1.** Recording conditions for video comparison, home-cage pharmacology and the historical beam-break studies.

| | Video agreement (Truly Labs) | Pair-housed run (H. Lundbeck A/S) | Single-housed runs (H. Lundbeck A/S) | Historical beam-break tests (H. Lundbeck A/S) |
|---|---|---|---|---|
| Cage type and dimensions | the same TrackPaw-instrumented high type III cage as the home-cage runs, on the 365 mm by 204 mm floor | the same instrumented cage as the single-housed runs, 16 of them | TrackPaw-instrumented high type III cage, 16 cm high, on the same 365 mm by 204 mm floor | Makrolon type III low cage, empty, with 8 photocells whose beams cross the cage on one axis, 5 cm apart |
| Animals per cage | one, two or three; 11 mice in ten recording sessions | two | one | one, tested alone |
| Animals | 11 female C57BL/6 mice: three in the 2026-05-19 pilot (Janvier), 20 weeks old and 22.3 to 29.6 g on the recording day; eight in the 2026-06-16 sessions (Janvier), 10 weeks old and about 20 g; none had received any substance or procedure before the study, other than the RFID transponder and the ear or tail marks they carried for the recordings | 32 male C57BL/6JCrl, the cohort the 16 are drawn from, 21 ± 1 g nominal at dosing; arrived on 16 April 2026 at about 5 weeks of age and 17 to 20 g; data from 26, in 13 cages | 16 male C57BL/6JCrl (Charles River, Germany), 25 ± 3 g nominal at the light-phase run and 27.8 ± 1.4 g measured at the dark-phase run; about 11 weeks old at the light-phase run and about 20 weeks old at the dark-phase run | male C57BL/6JCrl (Charles River, Germany), 22 ± 2 g nominal at testing |
| Bedding, nesting material, shelter, elevated structures | bedding only, no nesting material or shelter | aspen bedding, a house, nesting material and a shelf | aspen bedding, a house, nesting material and a polycarbonate shelf | none; the test cage is empty |
| Food and water access | no food hopper or water bottle in the cage during a recording | free access to food and water | ad libitum food and tap water, the hopper and the bottle at the front of the cage | free access to food and water in the home cage; none in the test cage |
| Lid configuration for the video recording | filmed from directly above with the cage open at the top, the camera 40 cm above the floor; no lid | not filmed | wire-bar lid with the food hopper; not filmed | not filmed |

| | Video agreement (Truly Labs) | Pair-housed run (H. Lundbeck A/S) | Single-housed runs (H. Lundbeck A/S) | Historical beam-break tests (H. Lundbeck A/S) |
| --- | --- | --- | --- | --- |
| Acclimatization | 13 days in the facility, from arrival on 2026-06-03, before the 2026-06-16 recordings; 90 days in the facility, from arrival on 2026-02-18, before the 2026-05-19 pilot; none to the TrackPaw cage, which the mice entered only for the recordings | chipped and housed in the instrumented cages on 16 April 2026 and acclimatized there for six days before the first dose; this run preceded the light-phase run by about five weeks | single housed in the instrumented cages from 21 May 2026, six days before the first light-phase dose, the day all 16 cages began recording; the dark-phase run followed the light-phase run by nine weeks, housed in the instrumented cages on 27 July, two days before its first dose, after at least two weeks on the reversed light/dark cycle | placed alone in the test cage 90 min before the dose in the light-phase studies and 150 min before it in the dark-phase studies; dark-phase tests after at least 14 days on the reversed light/dark cycle |
| Light/dark schedule and test phase | light phase | light phase, lights on at 06:00 and dosing 07:01 to 07:30, mice dosed cage by cage | light-phase run, lights on at 06:00 and dosing 07:44 to 08:12; dark-phase run, lights off from 06:00 to 18:00 and dosing 10:30 to 10:40 | light-phase records, lights on from 06:00 to 18:00; dark-phase records under a reversed light/dark cycle, lights off from 06:00 to 18:00 |
| Handling, transfer and habituation | housed in standard type III cages; moved into the TrackPaw cage for each recording without prior habituation to it, and back to their home cage after and between recordings; picked up by hand (cupped) or with a tunnel, not by the tail | no transfer; each mouse is picked up with a tunnel for its subcutaneous injection and returns to the cage it is recorded in, with its cage-mate | no transfer; the mouse is picked up with a tunnel for the subcutaneous injection and returns to the cage it is recorded in | tail handled in the 2017 to 2021 studies and tunnel handled in the 2025 studies, except for placement in the test cage and dosing; transferred alone to the test cage 90 min before the dose in the light-phase studies and 150 min before it in the dark-phase studies; taken out of the test cage and returned for an injection of the vehicle of the study’s test compound 30 min before the dose and for the subcutaneous dose, recording continuing; recorded in the test cage to the end of the test |

|  | Video agreement (Truly Labs) | Pair-housed run (H. Lundbeck A/S) | Single-housed runs (H. Lundbeck A/S) | Historical beam-break tests (H. Lundbeck A/S) |
| --- | --- | --- | --- | --- |
| Recording | overhead video tracked with idtracker.ai (version 3), one trajectory per mouse, calibrated to millimetres and aligned to the floor recording by clock time; twelve video files from ten recording sessions; 554 animal-minutes used for both measures; the floor recorded at the same time on corealgo v6 | continuous floor recording across both cross-overs, analysed in the same windows and bins; corealgo v6 | continuous floor recording from housing to several days after the second dose, analysed from 45 min before to 200 min after each dose in 5-minute bins; corealgo v6 | beam-break activity counts per 5-minute bin, analysed from placement, 90 min before the dose, to 90 min after it in the light-phase studies and from 65 min before to 200 min after the dose in the dark-phase studies |

**Table S2.** Similarity in distance travelled between cage-mates in the pair-housed run, quantified by the intraclass correlation coefficient (ICC).

| Cross-over | Window (min) | Cages | ICC | Design effect |
| --- | --- | --- | --- | --- |
| Amphetamine cross-over | pre-dose, −45 to 0 | 13 | 0.35 | 1.35 |
| | 0 to 30 | 13 | 0.22 | 1.22 |
| | 30 to 60 | 13 | 0.30 | 1.30 |
| | 60 to 90 | 13 | −0.09 | 0.91 |
| | 90 to 120 | 13 | 0.24 | 1.24 |
| | 120 to 150 | 13 | 0.66 | 1.66 |
| | 150 to 180 | 13 | 0.02 | 1.02 |
| Haloperidol cross-over | pre-dose, −45 to 0 | 13 | 0.38 | 1.38 |
| | 0 to 30 | 13 | 0.14 | 1.14 |
| | 30 to 60 | 13 | 0.13 | 1.13 |
| | 60 to 90 | 13 | 0.42 | 1.42 |
| | 90 to 120 | 13 | 0.13 | 1.13 |
| | 120 to 150 | 13 | 0.47 | 1.47 |
| | 150 to 180 | 13 | 0.25 | 1.25 |

The one-way random-effects estimate uses 13 cages after removing treatment and dosing-day means and averaging each mouse’s values across its two dosing days. For two mice per cage, 1 + ICC describes the variance multiplier for these across-day averages relative to treating cage-mates as independent. It does not estimate the variance multiplier for the cross-over treatment contrast. Negative ICC estimates are retained rather than set to zero.

**Table S3.** Period-adjusted effects of amphetamine in pair-housed mice.

| Measure | Window (min) | n | Active − vehicle, 95 % CI | Holm p | q | d_z | Detectable at 80 % power |
| --- | --- | --- | --- | --- | --- | --- | --- |
| Distance travelled (cm) | pre-dose, −45 to 0 | 13 | −232 (−578 to 114) | p = 0.17 | — | −0.43 | 441 |
| | 0 to 30 | 13 | 736 (252 to 1 220) | 0.019 | 0.0097 | 0.97 | 616 |
| | 30 to 60 | 13 | 1 641 (1 028 to 2 254) | 0.0005 | 0.0003 | 1.71 | 780 |
| | 60 to 90 | 13 | 993 (600 to 1 387) | 0.0007 | 0.0003 | 1.61 | 501 |
| | 90 to 120 | 13 | 788 (526 to 1 049) | 0.0002 | 0.0002 | 1.88 | 333 |
| | 120 to 150 | 13 | 289 (32 to 547) | 0.062 | 0.037 | 0.72 | 328 |
| | 150 to 180 | 13 | 54 (−151 to 258) | 0.57 | 0.57 | 0.17 | 260 |
| Time off the floor (percentage points) | pre-dose, −45 to 0 | 13 | −4.2 (−9.2 to 0.8) | p = 0.094 | — | −0.53 | 6.4 |
| | 0 to 30 | 13 | 32.3 (21.2 to 43.3) | 0.0002 | 0.0001 | 1.80 | 14.1 |
| | 30 to 60 | 13 | 47.0 (40.0 to 53.9) | <0.0001 | <0.0001 | 3.51 | 8.8 |
| | 60 to 90 | 13 | 21.1 (14.4 to 27.8) | 0.0001 | <0.0001 | 2.00 | 8.5 |
| | 90 to 120 | 13 | 10.6 (5.9 to 15.4) | 0.0013 | 0.0007 | 1.36 | 6.0 |
| | 120 to 150 | 13 | 3.9 (0.6 to 7.1) | 0.047 | 0.028 | 0.70 | 4.1 |
| | 150 to 180 | 13 | 3.4 (−1.9 to 8.7) | 0.19 | 0.19 | 0.41 | 6.7 |
| Time in front zone (percentage points) | pre-dose, −45 to 0 | 10 | −14.7 (−30.4 to 1.0) | p = 0.062 | — | −0.72 | 19.0 |
| | 0 to 30 | 12 | 33.2 (20.8 to 45.5) | 0.0008 | 0.0008 | 1.82 | 15.5 |
| | 30 to 60 | 12 | 36.8 (16.2 to 57.5) | 0.0097 | 0.0039 | 1.19 | 26.0 |
| | 60 to 90 | 12 | 38.0 (21.7 to 54.4) | 0.0021 | 0.0012 | 1.20 | 20.6 |
| | 90 to 120 | 11 | 23.7 (10.8 to 36.6) | 0.0097 | 0.0039 | 1.10 | 15.9 |
| | 120 to 150 | 10 | 7.4 (−8.1 to 22.8) | 0.61 | 0.36 | 0.35 | 18.8 |

| Measure | Window (min) | n | Active − vehicle, 95 % CI | Holm p | q | d_z | Detectable at 80 % power |
|---|---|---|---|---|---|---|---|
| | 150 to 180 | 12 | 0.8 (−4.8 to 6.4) | 0.76 | 0.76 | 0.07 | 7.1 |

Values are treatment differences with 95 % confidence intervals; n is the number of cages, each represented by the mean of its two mice. Holm p is adjusted by Holm’s procedure across the six post-dose windows of each measure, the primary test; q is the Benjamini–Hochberg-adjusted p across the same windows, a sensitivity analysis; d_z is the paired standardized effect. d_z uses the unadjusted paired difference, which can differ in sign from the period-adjusted estimate when the sequence groups are unequal. The detectable effect is a normal approximation for 80 % power at a two-sided 5 % significance level: (1.96 + 0.8416) times the treatment estimate’s standard error. It uses the observed variability and does not account for the finite degrees of freedom of the t test or adjustment for multiple comparisons. Pre-dose comparisons carry unadjusted p values.

**Table S4.** Period-adjusted effects of haloperidol in pair-housed mice.

| Measure | Window (min) | n | Active − vehicle, 95 % CI | Holm p | q | d_z | Detectable at 80 % power |
|---|---|---|---|---|---|---|---|
| Distance travelled (cm) | pre-dose, −45 to 0 | 13 | 186 (35 to 337) | p = 0.021 | — | 0.59 | 193 |
| | 0 to 30 | 11 | −94 (−329 to 140) | 1.00 | 0.65 | 0.01 | 290 |
| | 30 to 60 | 12 | −92 (−295 to 110) | 1.00 | 0.65 | −0.05 | 255 |
| | 60 to 90 | 13 | −51 (−295 to 193) | 1.00 | 0.65 | −0.07 | 311 |
| | 90 to 120 | 13 | −38 (−192 to 117) | 1.00 | 0.65 | −0.12 | 197 |
| | 120 to 150 | 13 | −36 (−92 to 19) | 1.00 | 0.65 | −0.42 | 70 |
| | 150 to 180 | 13 | −18 (−76 to 40) | 1.00 | 0.65 | −0.21 | 74 |
| Time off the floor (percentage points) | pre-dose, −45 to 0 | 13 | 2.1 (−0.8 to 5.0) | p = 0.14 | — | 0.39 | 3.7 |
| | 0 to 30 | 12 | −1.5 (−7.0 to 3.9) | 1.00 | 0.69 | −0.06 | 6.9 |
| | 30 to 60 | 12 | −1.2 (−6.0 to 3.5) | 1.00 | 0.69 | −0.17 | 6.0 |
| | 60 to 90 | 13 | −3.4 (−9.0 to 2.2) | 1.00 | 0.69 | −0.39 | 7.2 |
| | 90 to 120 | 13 | −2.2 (−8.2 to 3.8) | 1.00 | 0.69 | −0.24 | 7.6 |
| | 120 to 150 | 13 | −0.0 (−9.7 to 9.7) | 1.00 | 1.00 | 0.00 | 12.4 |
| | 150 to 180 | 13 | −3.1 (−10.1 to 4.0) | 1.00 | 0.69 | −0.27 | 8.9 |
| Time in front zone (percentage points) | pre-dose, −45 to 0 | 12 | 0.1 (−6.2 to 6.5) | p = 0.96 | — | −0.05 | 7.9 |
| | 0 to 30 | 10 | −0.3 (−14.6 to 14.1) | 1.00 | 0.97 | 0.03 | 17.4 |
| | 30 to 60 | 12 | −4.3 (−18.4 to 9.8) | 1.00 | 0.72 | −0.05 | 17.7 |
| | 60 to 90 | 13 | −2.9 (−14.5 to 8.8) | 1.00 | 0.72 | −0.08 | 14.8 |
| | 90 to 120 | 12 | −2.2 (−10.1 to 5.7) | 1.00 | 0.72 | −0.13 | 9.9 |
| | 120 to 150 | 12 | −2.9 (−7.6 to 1.8) | 1.00 | 0.72 | −0.45 | 5.9 |
| | 150 to 180 | 12 | −1.5 (−5.1 to 2.2) | 1.00 | 0.72 | −0.31 | 4.6 |

Columns and adjustments follow Table S3. Detectable decreases expressed relative to vehicle distance are reported in Supplementary results.

**Table S5.** Period-adjusted effects of amphetamine in the single-housed light-phase run.

| Measure | Window (min) | n | Amphetamine − vehicle, 95 % CI | Holm p | q | d_z |
|---|---|---|---|---|---|---|
| Distance travelled (cm) | pre-dose, −45 to 0 | 16 | 18 (−262 to 297) | p = 0.89 | — | 0.03 |
| | 0 to 30 | 15 | 1 670 (1 276 to 2 064) | <0.0001 | <0.0001 | 2.32 |
| | 30 to 60 | 16 | 2 342 (1 707 to 2 977) | <0.0001 | <0.0001 | 2.05 |

| Measure | Window (min) | n | Amphetamine − vehicle, 95 % CI | Holm p | q | d_z |
|---|---|---|---|---|---|---|
| | 60 to 90 | 16 | 2 078 (1 514 to 2 642) | <0.0001 | <0.0001 | 2.04 |
| | 90 to 120 | 16 | 1 638 (1 240 to 2 035) | <0.0001 | <0.0001 | 2.21 |
| | 120 to 150 | 16 | 1 121 (786 to 1 457) | <0.0001 | <0.0001 | 1.81 |
| | 150 to 180 | 16 | 644 (299 to 989) | 0.0013 | 0.0013 | 1.03 |
| Time off the floor (percentage points) | pre-dose, −45 to 0 | 16 | −0.5 (−4.4 to 3.4) | p = 0.78 | — | −0.07 |
| | 0 to 30 | 15 | 31.1 (23.4 to 38.9) | <0.0001 | <0.0001 | 2.22 |
| | 30 to 60 | 16 | 45.5 (34.8 to 56.1) | <0.0001 | <0.0001 | 2.03 |
| | 60 to 90 | 16 | 51.8 (44.0 to 59.5) | <0.0001 | <0.0001 | 3.11 |
| | 90 to 120 | 16 | 35.2 (27.7 to 42.6) | <0.0001 | <0.0001 | 2.63 |
| | 120 to 150 | 16 | 15.6 (10.6 to 20.7) | <0.0001 | <0.0001 | 1.72 |
| | 150 to 180 | 16 | 7.3 (0.1 to 14.4) | 0.048 | 0.048 | 0.54 |
| Time in front zone (percentage points) | pre-dose, −45 to 0 | 16 | −3.4 (−18.2 to 11.4) | p = 0.63 | — | −0.13 |
| | 0 to 30 | 15 | 27.3 (12.9 to 41.7) | 0.0026 | 0.0015 | 0.97 |
| | 30 to 60 | 15 | 49.0 (36.2 to 61.8) | <0.0001 | <0.0001 | 2.08 |
| | 60 to 90 | 15 | 60.5 (45.4 to 75.7) | <0.0001 | <0.0001 | 1.96 |
| | 90 to 120 | 16 | 51.8 (39.2 to 64.4) | <0.0001 | <0.0001 | 2.20 |
| | 120 to 150 | 16 | 41.2 (28.1 to 54.2) | <0.0001 | <0.0001 | 1.75 |
| | 150 to 180 | 16 | 23.4 (6.4 to 40.3) | 0.010 | 0.010 | 0.76 |

Values are treatment differences with 95 % confidence intervals; n is the number of mice. Holm p is adjusted by Holm’s procedure across the six post-dose windows of each measure, the primary test; q is the Benjamini–Hochberg-adjusted p across the same windows, a sensitivity analysis; d_z is the paired standardized effect. Pre-dose comparisons carry unadjusted p values. Missing bins reduce n in the first window for all measures and in two further windows for time in the front zone.

**Table S6.** Period-adjusted effects of amphetamine in the single-housed dark-phase run.

| Measure | Window (min) | n | Amphetamine − vehicle, 95 % CI | Holm p | q | d_z |
|---|---|---|---|---|---|---|
| Distance travelled (cm) | pre-dose, −45 to 0 | 16 | 11 (−288 to 309) | p = 0.94 | — | 0.02 |
| | 0 to 30 | 14 | 1 840 (1 253 to 2 427) | <0.0001 | <0.0001 | 1.75 |
| | 30 to 60 | 14 | 3 751 (3 083 to 4 419) | <0.0001 | <0.0001 | 3.44 |
| | 60 to 90 | 14 | 2 728 (2 068 to 3 389) | <0.0001 | <0.0001 | 2.50 |
| | 90 to 120 | 14 | 602 (146 to 1 057) | 0.042 | 0.021 | 0.73 |
| | 120 to 150 | 16 | 166 (−39 to 371) | 0.21 | 0.12 | 0.45 |
| | 150 to 180 | 16 | 129 (−151 to 410) | 0.34 | 0.34 | 0.25 |
| Time off the floor (percentage points) | pre-dose, −45 to 0 | 16 | −4.3 (−14.0 to 5.5) | p = 0.36 | — | −0.22 |
| | 0 to 30 | 14 | 34.8 (24.1 to 45.5) | <0.0001 | <0.0001 | 1.99 |
| | 30 to 60 | 14 | 32.4 (18.5 to 46.3) | 0.0014 | 0.0008 | 1.36 |
| | 60 to 90 | 14 | 18.4 (3.5 to 33.3) | 0.079 | 0.040 | 0.74 |
| | 90 to 120 | 14 | 5.7 (−1.2 to 12.7) | 0.20 | 0.12 | 0.43 |
| | 120 to 150 | 16 | −0.7 (−8.0 to 6.7) | 0.85 | 0.85 | −0.05 |
| | 150 to 180 | 16 | 9.8 (−0.7 to 20.3) | 0.20 | 0.099 | 0.51 |
| Time in front zone (percentage points) | pre-dose, −45 to 0 | 15 | 2.8 (−14.8 to 20.4) | p = 0.74 | — | 0.11 |
| | 0 to 30 | 14 | 47.7 (34.1 to 61.2) | <0.0001 | <0.0001 | 2.10 |
| | 30 to 60 | 14 | 23.6 (−4.3 to 51.5) | 0.36 | 0.18 | 0.53 |
| | 60 to 90 | 13 | 10.6 (−8.8 to 30.1) | 0.40 | 0.25 | 0.35 |

| Measure | Window (min) | n | Amphetamine − vehicle, 95 % CI | Holm p | q | d_z |
|---|---|---|---|---|---|---|
| | 90 to 120 | 14 | 18.8 (−0.7 to 38.3) | 0.29 | 0.17 | 0.60 |
| | 120 to 150 | 16 | 10.7 (−3.6 to 25.0) | 0.39 | 0.19 | 0.42 |
| | 150 to 180 | 15 | 16.4 (−9.8 to 42.6) | 0.40 | 0.24 | 0.36 |

Columns and adjustments follow Table S5. Two cages were not connected for about two hours after amphetamine dosing, reducing n to 14 in the affected windows. Missing front-zone values further reduce n in three windows.

**Table S7.** Pre-dose activity before the first treatment, compared between the active-first and vehicle-first sequence groups.

| Run | Measure | Active-first − vehicle-first, 95 % CI | Welch p |
|---|---|---|---|
| Pair-housed, amphetamine | Distance travelled (cm) | −179 (−582 to 224) | 0.35 |
| | Time off the floor (percentage points) | −2.9 (−9.3 to 3.5) | 0.34 |
| | Time in front zone (percentage points) | −12.3 (−43.8 to 19.1) | 0.40 |
| Pair-housed, haloperidol | Distance travelled (cm) | 170 (−280 to 619) | 0.42 |
| | Time off the floor (percentage points) | 1.2 (−5.7 to 8.1) | 0.70 |
| | Time in front zone (percentage points) | −3.0 (−28.5 to 22.5) | 0.79 |
| Light phase, single housed | Distance travelled (cm) | 120 (−286 to 527) | 0.53 |
| | Time off the floor (percentage points) | 0.6 (−5.5 to 6.7) | 0.83 |
| | Time in front zone (percentage points) | 3.0 (−13.8 to 19.9) | 0.70 |
| Dark phase, single housed | Distance travelled (cm) | 292 (−171 to 755) | 0.20 |
| | Time off the floor (percentage points) | 5.2 (−12.9 to 23.3) | 0.55 |
| | Time in front zone (percentage points) | 16.9 (−11.2 to 44.9) | 0.22 |

Values are mean differences with Welch 95 % confidence intervals and p values. The two single-housed runs have 8 mice per sequence, with 7 for time in the front zone in the dark-phase run, where one mouse’s window lacks a value. The pair-housed cross-overs are counted in cages, 7 per sequence against 6, with 6 and 6 for time in the front zone in the amphetamine cross-over and 7 and 5 in the haloperidol cross-over, for the same reason. Distance is the window sum over 45 min; the two other measures are the mean share over the window’s bins.

**Table S8.** Period-adjusted differences in distance travelled before dosing.

| Run | Slice (min) | n | Active − vehicle, 95 % CI | p |
|---|---|---|---|---|
| Pair-housed, amphetamine | −45 to 0 | 13 | −232 (−578 to 114) | 0.17 |
| | −45 to −30 | 13 | −110 (−267 to 48) | 0.15 |
| | −30 to −15 | 13 | −93 (−216 to 31) | 0.13 |
| | −15 to 0 | 13 | −30 (−149 to 89) | 0.59 |
| Pair-housed, haloperidol | −45 to 0 | 13 | 186 (35 to 337) | 0.021 |
| | −45 to −30 | 13 | 107 (−46 to 259) | 0.15 |
| | −30 to −15 | 13 | 58 (−3 to 119) | 0.060 |
| | −15 to 0 | 13 | 21 (−58 to 100) | 0.57 |
| Light phase, single housed | −45 to 0 | 16 | 18 (−262 to 297) | 0.89 |
| | −45 to −30 | 16 | −8 (−128 to 112) | 0.89 |
| | −30 to −15 | 16 | 7 (−111 to 125) | 0.90 |

| Run | Slice (min) | n | Active − vehicle, 95 % CI | p |
| --- | --- | --- | --- | --- |
| | −15 to 0 | 16 | 19 (−78 to 115) | 0.68 |
| Dark phase, single housed | −45 to 0 | 16 | 11 (−288 to 309) | 0.94 |
| | −45 to −30 | 16 | −7 (−146 to 132) | 0.91 |
| | −30 to −15 | 16 | 61 (−80 to 202) | 0.37 |
| | −15 to 0 | 16 | −43 (−179 to 93) | 0.51 |

Each run is shown over the full 45-minute window and three 15-minute windows, with 95 % confidence intervals and unadjusted p values. n is cages for the pair-housed cross-overs and mice for the single-housed runs.

#### Supplementary figures

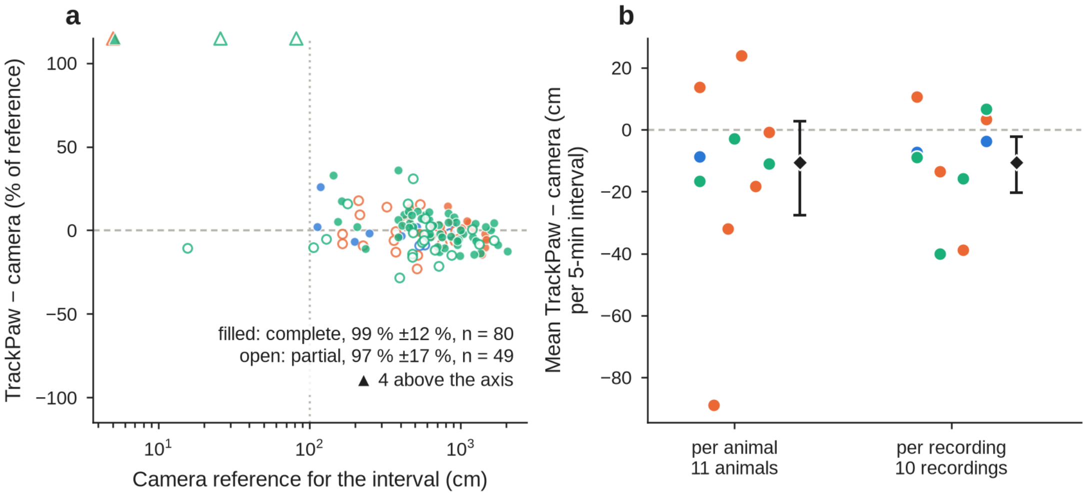


***Supplementary Fig. S1.*** *Distance agreement for the 5-minute bins for each mouse in Figure 3a to c. (a) Relative difference against reference distance on a logarithmic axis, coloured by the number of mice per cage. Filled markers represent complete 5-minute bins and open markers represent bins containing one to four reference minutes, with pooled ratio and spread shown for each group. The dotted line marks the 100 cm threshold used to summarize relative differences. Four values above the plotted range are shown as triangles at the upper edge. Eight bins with zero reference distance are omitted from panel a because relative error is undefined. (b) Mean differences per mouse and recording, with the pooled mean and cluster-bootstrap 95 % intervals in black. Resampling used whole mice or recordings, respectively. Ten recording sessions, 11 mice, 129 bins.*

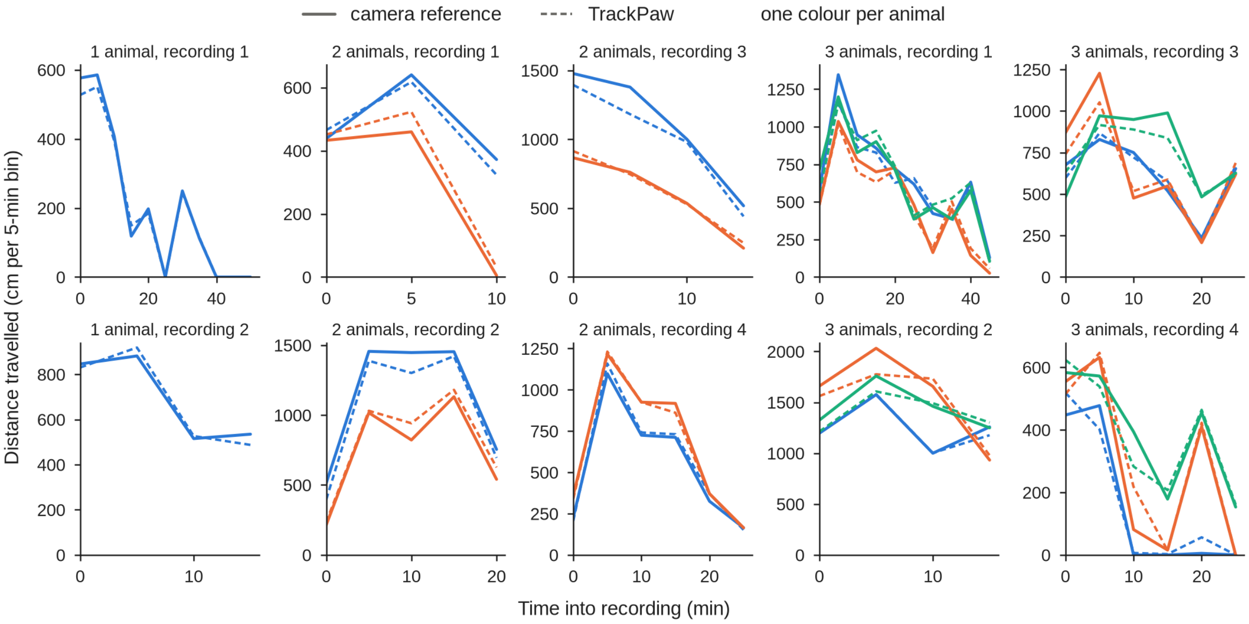


***Supplementary Fig. S2.*** *Every video recording, mouse by mouse. Distance per 5-minute bin from the video reference (solid) and from TrackPaw (dashed), one colour per mouse, one panel per recording, grouped by the number of mice in the cage. The panels start at each recording’s first reference-covered bin and end at its last.*

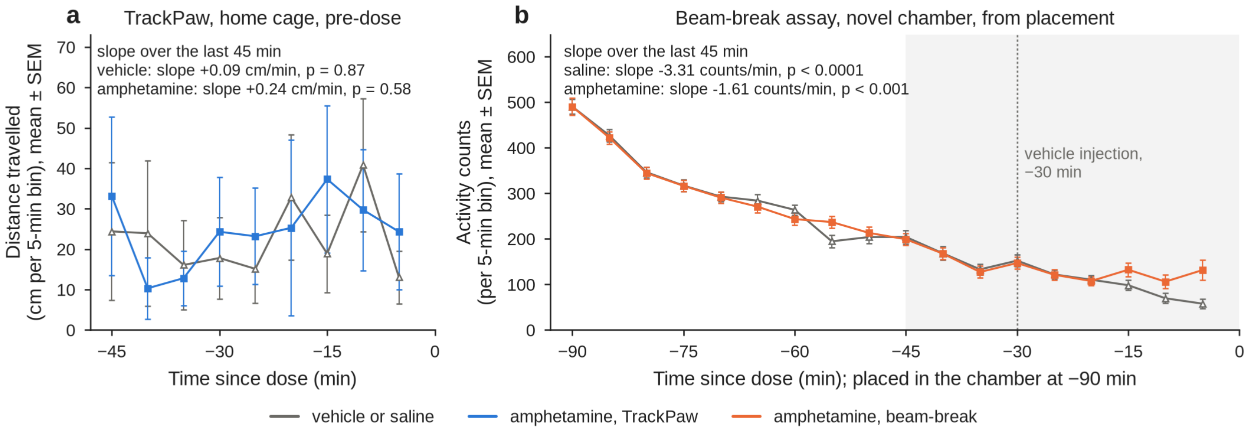


***Supplementary Fig. S3.*** *Activity before dosing in the two systems during the light phase. (a) TrackPaw distance travelled per 5-minute bin over the 45 min before the dose, mean ± SEM per arm, with the mean per-animal slope and its test against zero. (b) Beam-break activity counts in the historical light-phase records over the whole recording before the dose, from placement in the test cage 90 min before it, with the vehicle injection 30 min before the dose marked; the slope is over the shaded last 45 min, as in (a), and both panels share one time scale.*

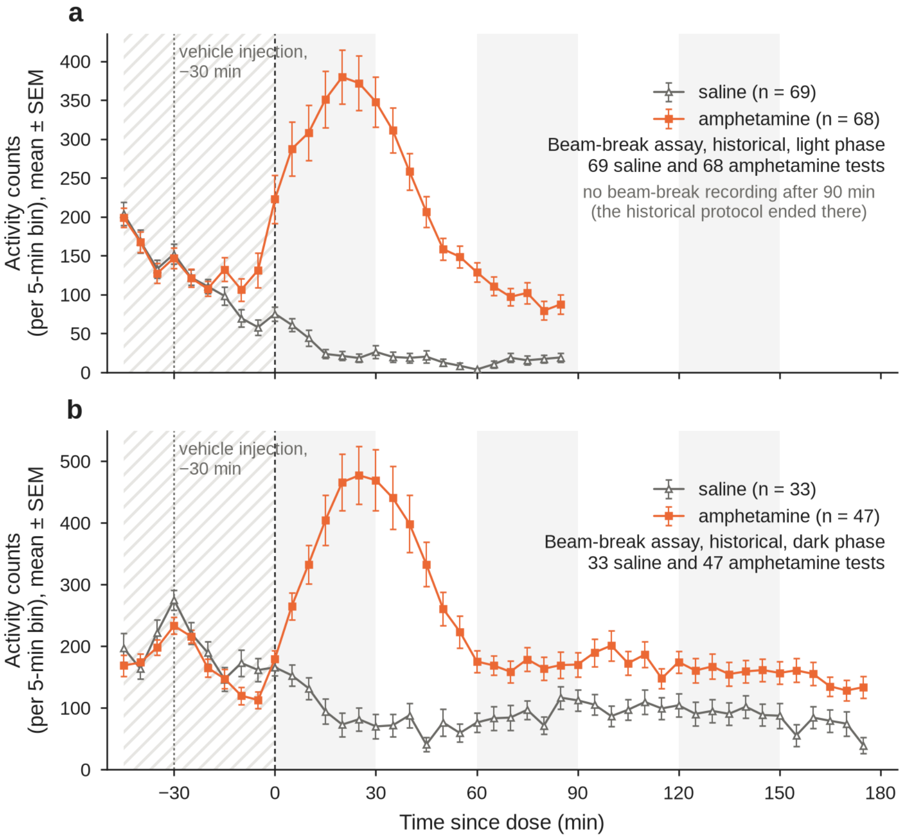


***Supplementary Fig. S4.*** *Historical beam-break responses to the amphetamine challenge. Activity counts per 5-minute bin after saline or d-amphetamine (2.0 mg base/kg, subcutaneously), mean ± SEM. Each test included an injection of the study compound’s vehicle about 30 min before dosing. (a) The light-phase records, 69 saline and 68 amphetamine tests from seven studies; the protocol ended at 90 min after the dose. (b) The dark-phase records, 33 saline and 47 amphetamine tests from three studies, recorded to 200 min.*

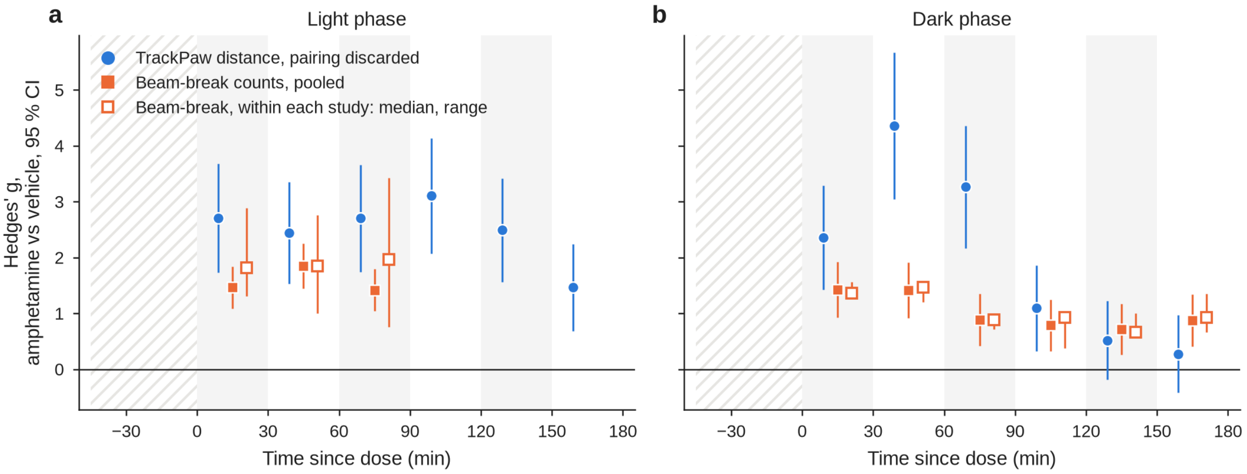


***Supplementary Fig. S5.*** *Standardized amphetamine effect sizes in the light phase (a) and dark phase (b). Hedges’ g expresses the treatment difference relative to between-animal variation in each system’s measure for each shared 30-minute window. For this descriptive analysis, TrackPaw treatment arms are treated as separate groups; the primary cross-over analysis retains pairing. Beam-break effects are shown both pooled across studies and within studies, as the median and range. Light-phase amphetamine means at 0 to 30 min ranged from 1 013 to 3 850 counts between historical studies, adding between-study variation to the pooled estimate. In the final two dark-phase windows, TrackPaw’s g was lower than the beam-break estimate while home-cage vehicle activity remained high. Differences in animals and recording conditions prevent interpreting these values as a ranking of sensitivity.*

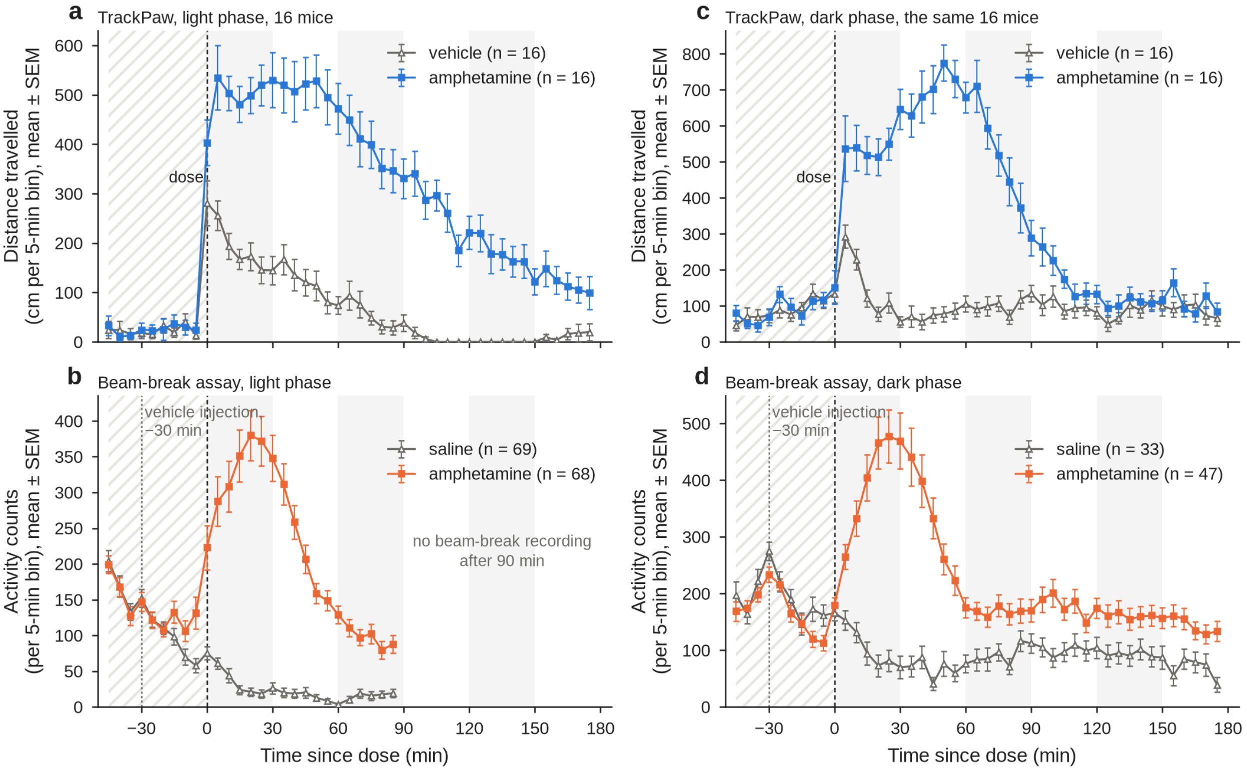



***Supplementary Fig. S6.*** *TrackPaw and the historical beam-break records on one time axis, the light phase (a, b) and the dark phase (c, d). (a, c) TrackPaw distance travelled per 5-minute bin, mean ± SEM, the same 16 mice in the cross-over in each phase. (b) Beam-break activity counts per 5-minute bin, mean ± SEM, 69 saline and 68 amphetamine tests from the light-phase records, each preceded about 30 min before the dose by an injection of the vehicle of that study’s test compound; the historical protocol ended at 90 min. (d) The same for the dark-phase records, 33 saline and 47 amphetamine tests, recorded to 200 min so that all six post-dose windows are shared. Each system is shown in its native units on a separate axis.*

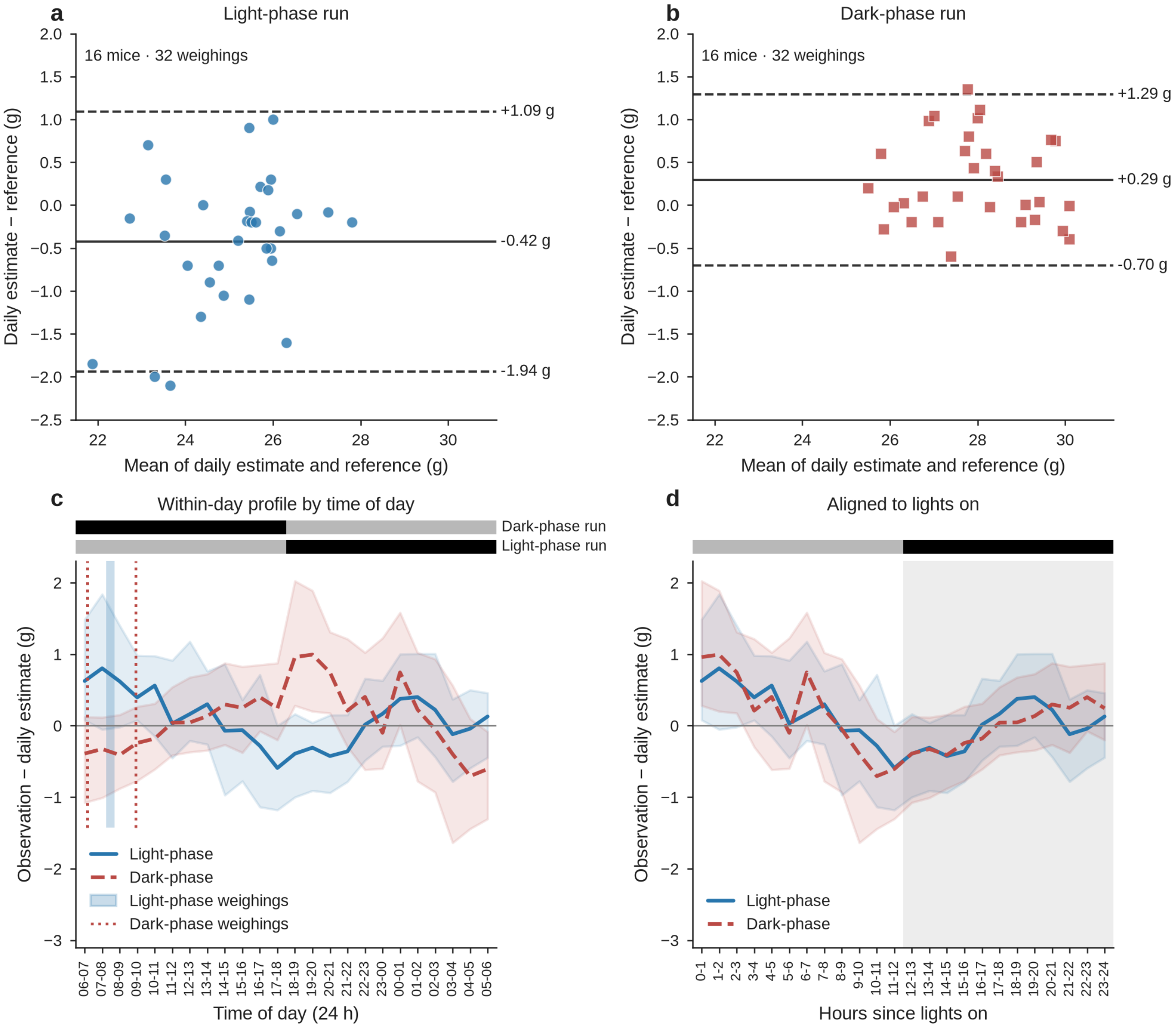


***Supplementary Fig. S7.*** *Daily body-weight estimates and scale-derived reference weights in the single-housed runs. (a, b) Daily estimate minus scale weight on the weighing days, plotted against their mean, in the light-phase (a) and dark-phase (b) runs. Solid lines indicate the mean difference and dashed lines the repeated-measures 95 % limits of agreement (Bland and Altman, 1999). (c, d) Hourly deviations of contributing floor observations from each mouse’s daily estimate, summarized by the median and interquartile range across animal-days without dosing, by time of day from 06:00, with each run’s light (grey) and dark (black) hours and the weighing times marked (c), and aligned to lights on, with the dark hours shaded (d). Panels c and d are an exploratory profile of observations, not an hourly or continuous body-weight metric. Agreement panels include 32 weighings per run; the profile uses 112 and 144 animal-days without dosing. Each run included 16 mice.*
